# Genomic signatures of immune escape identify shared antigenic profiles among *Plasmodium* antigens

**DOI:** 10.64898/2026.12.13.773716

**Authors:** Myo T. Naung, Alison Paolo Bareng, Balu Balan, Zahra Razook, Swapnil Tichkule, Andrew J. Guy, Somya Mehra, Somesh Mehra, Matthew Adams, Benson Kiniboro, Moses Laman, Inoni Betuela, D. Herbert Opi, Aaron Jex, James G Beeson, Tania De Koning-Ward, Leanne Robinson, Rory Bowden, Ivo Mueller, Shannon Takala-Harrison, Alyssa E. Barry

## Abstract

Antigenic diversity enables malaria parasites to evade naturally acquired and vaccine-induced immunity, yet distinguishing variants affecting immune recognition from other polymorphisms remains challenging. We sequenced 1005 sequential infections from 284 children in three Papua New Guinean cohorts to identify candidate immune-escape polymorphisms (IEPs) across 34 *P. falciparum* and 15 *P. vivax* antigens. Here we show that in both species, these polymorphisms (80 in *P. falciparum*, 42 in *P. vivax*) cluster in blood-stage antigens, particularly in exposed, antibody-relevant regions with signatures of balancing selection, including established immune-relevant sites in *P. falciparum* apical membrane antigen 1 (AMA1) and circumsporozoite protein (CSP). Shared features of these polymorphisms enable genome-wide prediction of immune-escape potential. Grouping antigen sequences by candidate IEPs reduces sequence diversity to 2 to 10 dominant putative serotypes per antigen, each defined by a distinct immune-escape profile, indicating antigenic diversity is lower than genetic diversity. Across 11,085 global *P. falciparum* genomes, the 3D7-like CSP serotype represented in RTS,S and R21 vaccines occurs in only 14 to 39% of sub-Saharan African infections, whereas an optimised three-serotype combination is estimated to represent over 90%. These findings support incorporating immune-relevant diversity into malaria vaccine design and provide a scalable framework for assessing vaccine-parasite mismatch across pathogens.

## Introduction

Immune escape is a recurrent evolutionary outcome across antigenically diverse pathogens, driven by host immune selection favouring variants that evade immune recognition while preserving essential biological functions^1–6^. Malaria remains a major global health burden, causing more than 600,000 deaths annually^17^, with *Plasmodium falciparum* and *P. vivax* responsible for most morbidity. Despite decades of research and recent vaccine approvals, parasite antigenic diversity and potential immune escape remain major barriers in developing highly efficacious malaria vaccines^4^. Parasite variants that evade existing immune recognition may establish high-density infections and cause symptomatic malaria, paralleling antigenic drift in influenza^8^, and variant replacement in SARS-CoV-2^9^. In malaria, this process may promote allele-specific immunity^5,10^ and breakthrough infections involving antigens expressed across different life-cycle stages. Because antibodies are key mediators of naturally acquired and vaccine-induced protection against clinical malaria ^11–19^, such allele-specific recognition may limit the breadth of protective immunity. Antibody-based antigenic classifications, such as serotypes, therefore provide a framework for characterising pathogen diversity beyond overall sequence similarity^20–23^. In *P. falciparum* Apical Membrane Antigen 1 (AMA1), a blood-stage antigen, hundreds of haplotypes can be partially collapsed into a few antigenically distinct putative serotypes, with Cluster 1 Loop (C1L) polymorphisms contributing substantially to this antigenic differentiation^3,24–26^. However, the relationship between genetic and antigenic diversity remains poorly characterised for other *Plasmodium* antigens, despite evidence that extensive sequence diversity may correspond to relatively few antigenically distinct variants^27,28^, providing a rationale for grouping parasite sequences into serotypes to inform vaccine design.

Parasite antigenic diversity may reduce vaccine-induced protection by creating mismatch between vaccine antigens and circulating parasite variants. Consistent with this, the WHO-approved *P. falciparum* vaccine RTS,S^4^, which targets circumsporozoite protein (CSP)^4,13,29,30^, has shown higher efficacy against infections carrying vaccine-matched CSP variants than against mismatched variants^4,13,29,30^. Similar allele-specific protection was observed in the merozoite surface protein 2 (MSP2) component of the Combination B vaccine in a Phase IIb trial in Papua New Guinea^31^ and an AMA1 vaccine trial in Mali^32^; resulting in limited overall vaccine efficacy in both trials. Similar challenges have been observed with pneumococcal conjugate vaccines, where vaccination-induced expansion of non-vaccine serotypes drove the development of higher-valency formulations incorporating seven, 13, and subsequently 20 serotypes. No licensed vaccine exists for *P. vivax*, despite nearly 3 billion people living at risk of infection across Asia, the Americas, and Africa^37^. A major challenge is that candidate vaccine antigens are often based on a limited number of laboratory reference strains, such as 3D7 for *P. falciparum*, Sal-1 or PvP01 for *P. viva*x, potentially underrepresenting antigenic diversity in endemic populations^25,38–44^. Under sustained vaccine pressure, non-vaccine variants may expand through allele-specific selection, consistent with sieve effects observed in RTS,S breakthrough infections^4^, progressively eroding vaccine efficacy unless formulations cover circulating diversity^40^.

Next-generation vaccine design, therefore, requires identifying polymorphisms that mediate immune escape, rather than simply characterising genetic diversity. This remains challenging because malaria parasites encode hundreds of immunogenic proteins, many of which are polymorphic^25,38–44^, but not all polymorphisms alter immune recognition^45^. Immune pressure can leave detectable signatures of selection in parasite genomes, including positive *Tajima’s D* measures consistent with balancing selection that maintains multiple variants of immunogenic proteins within a population^25,38,39,42,44,45^. However, *Tajima’s D* is also shaped by demographic processes, including transmission-related population contraction, and is therefore not specific to immune selection^43^. These findings suggest extensive genetic diversity can be resolved into fewer ‘antigenically distinct’ serotypes, although this has historically required decades of individual antigen-focused research. In semi-immune individuals, allele replacement between sequential infections preceding symptomatic malaria may identify variants escaping existing clinical immunity, with transitions between asymptomatic infections providing a background comparison^3^. This approach has been applied to well-characterised *P. falciparum* antigens such as AMA^45^, but not systematically extended across antigens from both major human malaria parasites, or translated into serotype-based strategies for antigen prioritisation and multivalent vaccine design.

Here, we present the comprehensive cross-species assessment of candidate immune-escape polymorphisms (IEPs) across 34 *P. falciparum* and 15 *P. vivax* antigens using longitudinal samples from three paediatric cohorts in Papua New Guinea. By quantifying changes in antigen polymorphism across sequential infections progressing from asymptomatic infection to symptomatic malaria, we identified a reproducible signature of immune escape calibrated using established immune-relevant sites in *P. falciparum* AMA1 and CSP antigens. We found IEPs were enriched in blood-stage antigens, surface-exposed conformational B-cell epitopes, distinctive amino acid substitutions, and variants under balancing selection, including. These features enabled IEPs to be predicted directly from sequence data, providing a scalable alternative to extensive longitudinal studies. Grouping parasite sequences by shared IEP profiles reduced extensive genetic diversity to a small number of putative serotypes. Across parasite populations, the vaccine-encoded 3D7 CSP haplotype, present in the RTS,S and R21 vaccines, represented only 19–40% of African infections, whereas a hypothetical three-serotype combination exceeded 90% representation. Together these findings provide a framework linking genomic surveillance to rational multivalent vaccine design.

## Results

### Targeted sequencing reveals extensive non-synonymous polymorphisms across *Plasmodium* antigen genes

Targeted long-read antigen sequencing, using hybridisation capture for *P. falciparum* and multiplex PCR amplification for *P. vivax* (**Methods**), generated variant data for 34 *P. falciparum* and 15 *P. vivax* antigen genes (**Supplementary Table 2**). The antigen panel included proteins implicated in host immune interactions, erythrocyte invasion and vaccine development, or identified in previous genetic and immunological studies, alongside conserved invasion-complex and mosquito-stage transmission proteins selected as internal reference targets expected to show limited immune escape. Target selection was based on evidence available at the time of study design and aimed to represent diverse biological functions and parasite life-cycle stages rather than comprehensively catalogue malaria antigens. The rationale for inclusion of individual genes is detailed in **Supplementary Table 2**. Variant data were generated for 34 *P. falciparum* antigens across 483 infection timepoints from two paediatric cohorts in PNG (Mugil-1, *n* = 219; Albinama, *n* = 264) and for 15 *P. vivax* antigens across 603 infection timepoints from the RO3 children’s cohort (**Extended Data Fig. 1, Supplementary Notes 1 and 2, Supplementary Tables 1**). After quality filtering and restricting the analysis to children with at least two infection timepoints (**Methods**), 402 *P. falciparum* infection timepoints (Mugil-1, n = 158; Albinama, n = 244) from 158 children were retained, with a mean of 2.5 infections per child (range, 2–6). Samples lacking longitudinal pairs (n=68) were excluded from within-host analyses but retained for population-level analyses. The final *P. vivax* dataset comprised 603 infection timepoints from 126 children with a mean of 4.8 infections per child (range, 2–13). Median per-amplicon depth was 136x for *P. falciparum* and 123x for *P. vivax*, supporting reliable antigen sequence recovery and downstream pooled analyses (**Supplementary Table 2**).

This longitudinal, cross-species dataset enabled systematic quantification of within-host allele turnover across the selected parasite protein panel. Across the 34 *P. falciparum* antigens, we identified 5,651 non-synonymous variants, including 863 in pre-erythrocytic, 3,672 in blood-stage and 1,116 in mosquito-stage transmission antigens. The 15 *P. vivax* antigens contained 1,268 non-synonymous variants, comprising 61 in pre-erythrocytic, 1,206 in blood-stage, and one in mosquito-stage transmission antigens (**Extended Data Table 1**).

### Within-host allele turnover identifies a restricted subset of candidate immune-escape polymorphisms (IEPs)

Not all sequence variation in malaria antigens reflects immune selection. Antigen polymorphisms may also arise through neutral drift, recombination, demographic history, linked selection, functional constraints or non-immune selective pressures, including antimalarial drug treatment^3,24,43,46–49^. We therefore applied a Bayesian within-host allele-turnover model to identify candidate immune-escape polymorphisms (IEPs) from background genetic diversity (**Extended Data Fig. 4, Supplementary Note 5)**. In this framework, IEPs were defined as non-synonymous polymorphisms exhibiting higher allelic turnover in sequential infections leading to symptomatic infections, compared to those leading to asymptomatic malaria, beyond the background allelic turnover expected within the same antigen (based on allele frequencies). Polymorphisms that did not meet these criteria were classified as non-IEPs, reflecting potential non-immune sources of genetic diversity, although this does not completely rule out a contribution to immune escape, as we expect some IEP signals to be undetectable due to sample size and/or low allele frequencies. Because this IEP classification was based on allele turnover associated with clinical outcome rather than direct measurements of immune responses, it could not distinguish antibody- from T-cell-mediated selection, despite the central role of antibody-mediated immunity in clinical malaria. We first evaluated the approach using well-characterised *P. falciparum* antigens AMA1 and CSP. At the selected candidate-IEP threshold, our approach recovered 11 of 15 previously implicated IEPs in AMA1 and 2 of 6 vaccine escape-associated positions in CSP identified in African settings (**Supplementary Table 6**). This included AMA1 C1L/hydrophobic-pocket residues^24,45,50,51^ and CSP Th2R/Th3R-region polymorphisms targeted by antibodies^18,52^ and associated with allele-specific immune responses and RTS,S breakthrough infections^4,29^(**Fig. 1A and Supplementary Note 5**). This concordance shows that the framework recovers established immune-relevant regions and extends previous turnover-based analyses^3^ through large-scale probabilistic modelling across multiple antigens and species. To assess the relationship between IEPs and antigenic diversity, we compared IEP distance with published AMA1 antibody-recognition and growth-inhibition data^27,53^. Using previously published antibody cross-recognition data for 87 pairwise comparisons between AMA1 alleles^27,53^, we found higher IEP distance was associated with reduced antibody cross-recognition between AMA1 alleles^27,53^ (Spearman’s ρ = 0.27, *P* = 0.01), whereas the association with non-IEP distance was weaker and not statistically significant (ρ = 0.12, *P* = 0.26). (**Supplementary Figure 3; see Supplementary Note 8 for methodological details**). This association supports the potential relevance of IEPs to differential antibody recognition. Overall, we identified 80 IEPs across 34 genes in *P. falciparum* and 42 across 14 *P. vivax* genes, representing 1.4% and 3.3% of their respective non-synonymous variants (**Fig. 1B, Extended Data Table 1**).

**Figure 1.**
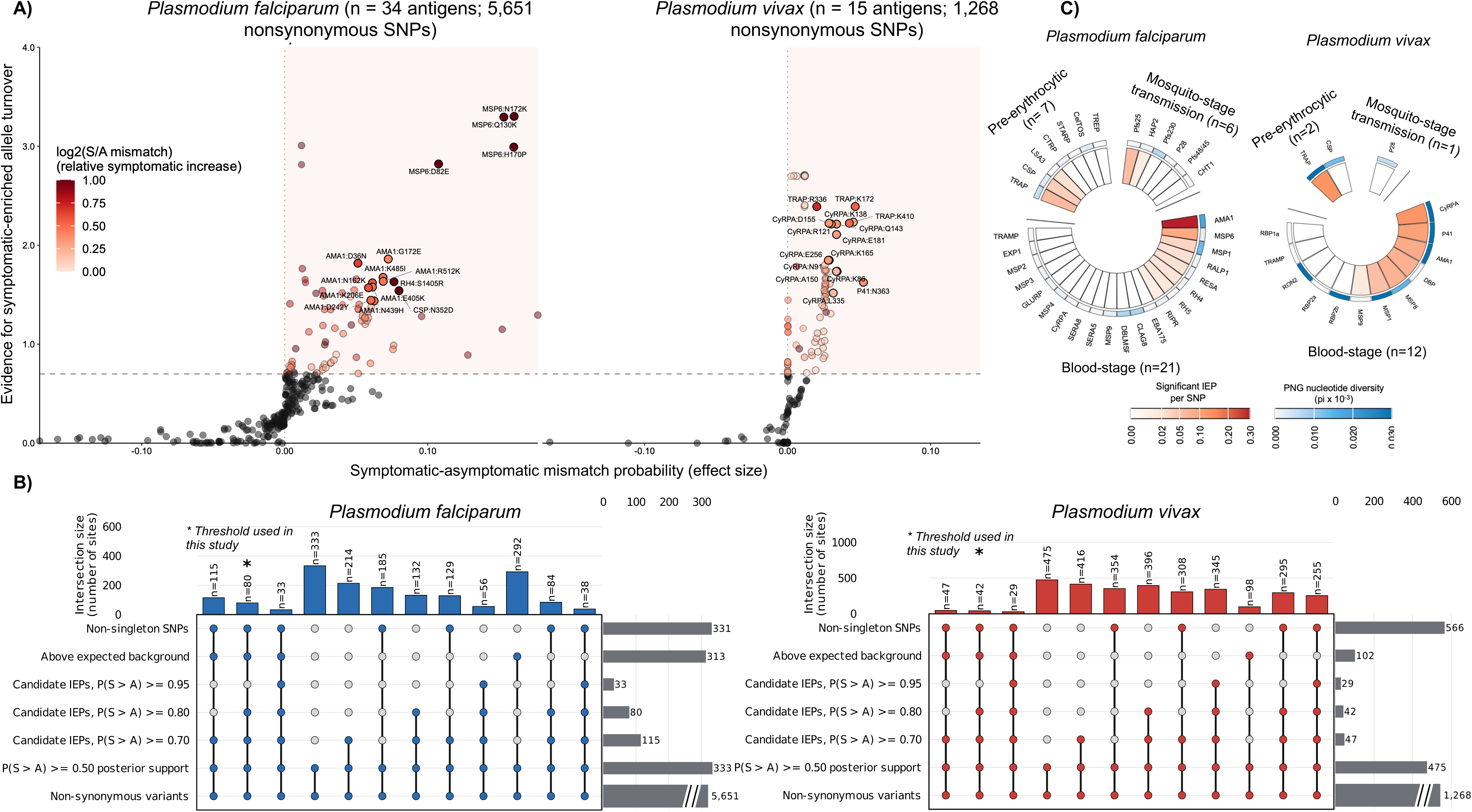
Genomic identification of candidate immune-escape polymorphisms in malaria parasites. **A)** Posterior evidence for immune-escape potential among polymorphic sites in *P. falciparum* and *P. vivax*. Each point represents a polymorphic amino-acid site, plotted by the posterior mean difference in allele mismatch between infection pairs preceding symptomatic and asymptomatic infections (x-axis) and the evidence for symptomatic-enriched allele turnover (y-axis). The y-axis value is calculated as -log_10_[1-P(symptomatic > asymptomatic)], with higher values indicating stronger posterior support for greater allele turnover before symptomatic infection. Candidate immune-escape polymorphisms are highlighted in red. Labelled candidates are annotated by antigen, 3D7-reference amino acid, residue position and alternative amino acid (for example, AMA1:D36N indicates an aspartate-to-asparagine substitution at AMA1 residue 36). Shaded regions indicate sites exceeding the posterior and effect-size thresholds used for prioritisation. **B)** Polymorphic sites retained across Bayesian posterior thresholds and sequential filtering steps used to define candidate immune-escape polymorphisms. UpSet plots show the number of sites retained after successive filters based on posterior support, expected mismatch differences between symptomatic and asymptomatic infections, and exclusion of rare variants, separately *for P. falciparum* and *P. vivax*. Bars indicate the number of polymorphic amino-acid sites retained at each stage and their intersections across filtering criteria. **C)** Distribution of candidate immune-escape polymorphisms for each antigen across parasite life-cycle stages in *P. falciparum* and *P. vivax*. Antigens are ordered by weighted immune-escape potential.

IEPs therefore represented a small subset of non-synonymous polymorphisms in both species, pinpointing immune-relevant sites rather than reflecting a subset of overall genetic diversity. In *P. falciparum*, AMA1, MSP6, and TRAP had the highest sequence-length-normalised IEP densities (**Fig. 1C**, **Extended Data Table 1**). PNG nucleotide diversity (*π*) varied across antigens but did not consistently correspond to IEP density. Several pre-erythrocytic, blood-stage and mosquito-stage transmission antigens showed detectable diversity but little or no candidate-IEP signal, including CELTOS (π = 0.00264), Pfs230 (π = 0.00680), Pfs48/45 (π = 0.000479) and Pfs25 (π = 0.000500), for which low candidate-IEP signal was expected given limited exposure to naturally acquired human immunity. Again, IEP density was not simply proportional to nucleotide diversity, as highly diverse antigens such as RBP2b (π = 0.198) showed no IEPs. Together, these patterns indicate that IEPs are enriched in specific antigenic contexts, including several blood-stage antigens, and are not simply proportional to standing sequence diversity.

### Candidate immune-escape polymorphisms mark exposed antigenic regions under balancing selection

We next examined whether IEPs showed reproducible population-genetic and residue-level features relevant to antibody recognition, although the IEP classification itself was agnostic to the immune effector involved. Given the central role of antibodies in malaria protection, an immune-escape signal would be expected to concentrate at residues accessible to antibody recognition. We therefore defined IEPs from longitudinal PNG sequence data and annotated each residue using MalariaGEN Pf7^54^ and Pv4^55^ population-genetic data, along with predicted B-cell epitope propensity, AlphaFold structure-derived relative solvent accessibility (RSA), secondary structure and amino-acid substitution properties (**Methods**). IEPs were compared with conserved residues and other non-synonymous polymorphisms. Across both species, IEPs were more likely to occur in predicted B-cell epitopes, showed greater surface accessibility and lower α-helical content, and displayed stronger evidence of balancing selection, particularly *Tajima’s D* (**Figs. 2A, B**). IEPs also exhibited non-random amino-acid substitution patterns consistent with altered antibody recognition under local structural constraint (**Fig. 2C)**. T-cell epitope enrichment was not assessed because peptide presentation is HLA-dependent and HLA genotype data were unavailable for these cohorts.

**Figure 2.**
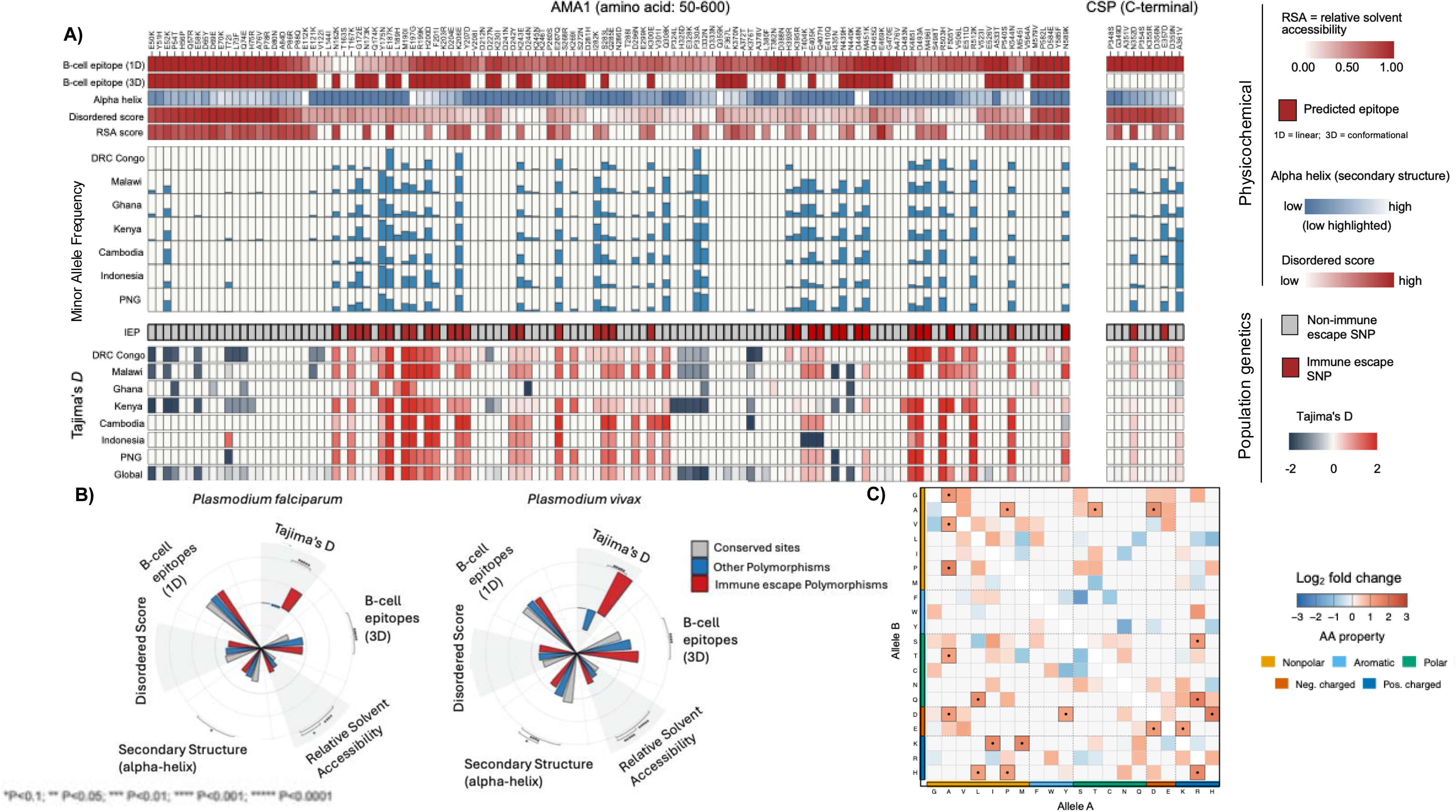
Functional, population-genetic and amino-acid substitution features of candidate immune-escape polymorphisms in malaria parasites. **A)** Functional and population-genetic characteristics of candidate immune-escape polymorphisms in *P. falciparum* AMA1 (amino acid: 50-600) and CSP (C-terminal). For each polymorphic amino-acid site with a global minor allele frequency (MAF) >1% in the MalariaGEN Pf7 dataset, annotations indicate predicted linear and conformational B-cell epitopes, α-helical secondary structure, disorder score and relative solvent accessibility (RSA), together with country-level allele frequencies and *Tajima’s D* across selected populations. B) Functional and population-genetic correlates of candidate immune-escape polymorphisms in *P. falciparum (Pf)* and *P. vivax (Pv)*. Radial plots compare the distribution of annotated features among conserved sites (n = 43,559; 27,531 in *Pf,* 16,028 in *Pv*), non-immune-escape polymorphisms (n = 6,797; 5,571 in *Pf,* 1226 in *Pv*) and candidate immune-escape polymorphisms (n = 122; 80 in *Pf,* 42 in *Pv*), highlighting features most strongly associated with candidate immune-escape sites in each species. C) Amino-acid substitution spectra of candidate immune-escape polymorphisms in *P. falciparum* and *P. vivax*. Heat maps show the weighted frequency of observed amino-acid substitutions among candidate immune-escape polymorphisms, grouped by amino-acid physicochemical class. Black dots indicate substitutions that are over-represented relative to the background polymorphism set in both *P. falciparum* and *P. vivax*.

In both species, IEPs mapped to exposed antigen regions likely targeted by antibody responses. In *P. falciparum*, these included the CSP Th3R epitope within the C-terminal region represented in RTS,S and R21 vaccine constructs; multiple AMA1 residues across domains I–III, including the polymorphic domain I surface^4,45,56,57^, TRAP residues in the von Willebrand factor A (vWA) region and proline-rich stalk^58^, and RH4 residues within or near the erythrocyte Complement Recptor-1 (CR1)-binding ectodomain^59^ (**Fig. 2A, Extended Data Table 1**). In RH5, candidate IEPs were concentrated in the N-terminal disordered region adjacent to, but not overlapping, the conserved RH5–Basigin binding interface, consistent with strong functional constraint at the receptor-binding site itself^43,60,61^. In *P. vivax*, candidate IEPs similarly mapped to functionally relevant antigen regions, including AMA1 domain I^62^, TRAP vWA and proline-rich stalk regions^58^, MSP1 polymorphic block regions^63,64^ and DBP region II and Duffy receptor-binding region^65,66^, with additional signals in CyRPA, P41 and MSP9. Together, these distributions suggest that IEPs preferentially occur in antibody-accessible or receptor-adjacent regions, potentially reflecting a balance between immune recognition and structural or functional constraints.

Residue-level comparisons further supported this antigenic signature in both species. IEPs were enriched at sites with positive mean PNG *Tajima’s D* in both *P. falciparum* and *P. vivax* (**Figs. 2A, B**), consistent with population-genetic signatures of balancing selection. Global *Tajima’s D* showed similar trends, although interpretation was limited by potential population-level confounding. To assess whether this pattern was specific to IEPs, we compared them with other non-synonymous polymorphisms in the same antigen set that did not meet the candidate-IEP threshold. In *P. falciparum*, IEPs were approximately three-fold enriched at *Tajima’s D*-positive sites relative to these non-IEP polymorphisms (50/80 versus 162/471; odds ratio = 3.17, Fisher’s exact test, P = 3.06 × 10^-6^). In *P. vivax*, this enrichment was stronger, with 33 of 42 IEPs (78.6%) occurring at *Tajima’s D*-positive sites compared with 260 of 910 non-IEP polymorphisms (odds ratio = 11.8, Fisher’s exact test, P = 7.28 × 10^-12^). Together, these findings indicate that IEPs preferentially occur at sites exhibiting population-level signatures consistent with balancing selection, although the strength of this relationship varied across antigens. In *P. falciparum*, IEPs exhibited higher mean relative solvent accessibility (RSA = 0.49) than other non-synonymous variants (RSA = 0.36) or conserved residues (RSA = 0.27), with strong evidence for differences among residue groups (Kruskal-Wallis, *P* = 1.17 × 10⁻⁷) (**Fig. 2B**). IEPs were also more frequently predicted to occur in conformational B-cell epitopes than conserved residues but showed only a modest difference from other non-synonymous variants (53.8%, 46.2% and 32.3%, respectively; χ², *P* = 1.07 × 10^-80^). IEPs also had lower α-helical content (29.9%) than the other two residue groups (34.0% and 37.1%, respectively; *P* = 0.025). The same pattern was observed in *P. vivax*: IEPs had higher mean relative solvent accessibility (RSA) than other non-synonymous variants and conserved residues (RSA = 0.55, 0.47 and 0.41, respectively; Kruskal-Wallis, *P* = 2.76 × 10^-19^). IEPs and other non-synonymous variants showed similar conformational B-cell epitope frequencies (62.5% and 62.2%), both higher than conserved residues (51.1%; χ², *P* = 5.35 × 10^-5^). Intrinsic disorder differed among residue groups overall (mean score, 0.41, 0.41 and 0.38; *P* = 9.22 × 10^-5^), whereas IEPs showed lower α-helical content than other non-synonymous variants and conserved residues (33.3%, 49.2% and 54.7%; χ², *P* = 1.98 × 10^-5^), consistent with preferential occurrence in non-helical regions that may be more accessible to antibodies^67^ (**Fig. 2B**). By contrast, predicted linear B-cell epitope propensity was not associated with IEP status in either species (*P* > 0.05). The substitution spectrum of IEPs was also non-random. Across *P. falciparum* and *P. vivax*, IEPs spanned 121 distinct reference-to-alternative amino-acid replacement classes (**Fig. 2C**). We compared the frequency of each amino-acid replacement class among IEPs with its frequency among genome-wide non-synonymous variants in Pf7 and Pv4 datasets. Nineteen substitution classes were enriched at least twofold relative to this genome-wide background, together accounting for 23.4% of weighted IEPs. The strongest enrichments involved alanine-to-proline, alanine-to-glycine, alanine-to-glutamate, alanine-to-aspartate and alanine-to-valine changes, which occurred 6.0-, 5.9-, 5.1-, 4.7- and 3.3-fold more often than expected, respectively (**Fig. 2C**). These enriched substitutions were dominated by alanine-involving changes spanning nonpolar-to-nonpolar and nonpolar-to-charged replacements, indicating that IEPs exhibit a distinct biochemical substitution profile rather than simply reflecting the genome-wide spectrum of non-synonymous variation.

Together, these findings show that non-random IEPs preferentially occur in antibody-accessible, structurally permissive, antigenically exposed regions, including predicted B-cell epitopes, disordered segments, and receptor-adjacent domains, where substitutions are less likely to disrupt essential binding or protein function. Conserved, structurally constrained or poorly accessible regions remained comparatively stable. Permutational multivariate analysis of variance (*PERMANOVA*) of these residue-level features, with permutations restricted within antigens, supported a statistically distinct but modest multivariate feature signature separating IEPs from other non-IEP polymorphic sites (R^2^=0.30%, FDR=0.0015). Species-specific analyses showed significant but modest separation in both *P. falciparum* (R² = 7.52%, FDR = 0.0015) and *P. vivax* (R² = 4.88%, FDR = 0.0040).

### Candidate immune-escape polymorphisms resolve antigen haplotypes into putative serotypes

A central challenge for vaccine design is distinguishing antigenic diversity likely to alter immune recognition from background sequence diversity. Because IEPs were associated with clinical outcomes and enriched in accessible B-cell epitope regions, we used their combined amino acid profiles to classify antigen ‘haplotypes’ (genotypes comprised of all polymorphisms) into putative serotypes (comprised only of IEPs). Haplotypes with identical IEP profiles were assigned to the same putative serotype (**Methods**). These represent predicted immune-relevant antigenic groups rather than experimentally validated serotypes. This approach grouped genetically diverse haplotypes into a smaller set of immune-escape-informed groups while retaining variation potentially relevant to antigenic recognition. Across *P. falciparum* antigens, haplotypes defined by all polymorphic sites were often highly diverse and sometimes occurred at low frequencies, whereas those defined by IEPs resolved into a smaller number of dominant putative serotypes in PNG (**Fig. 3, Extended Data Fig. 5**). For instance, TRAP, CSP, RH4, AMA1, MSP6, RESA, and RIPR each showed many low-frequency haplotypes (range = 30–422) that grouped onto a limited set of major putative serotypes (range = 2–7) (**Fig. 3, Extended Data Fig. 5, Extended Data Table 1**). In *P. falciparum*, CSP showed a particularly strong reduction, with 97 PNG haplotypes resolving into three dominant putative serotypes. A similar reduction was observed in *P. vivax*, where diverse all-SNP haplotypes across TRAP, AMA1, CyRPA, MSP1, MSP8, MSP9, DBP and P41 (range = 18–588 haplotypes) mapped onto fewer putative serotypes (range = 2–10) (**Fig. 3, Extended Data Fig. 5, Extended Data Table 1**).

**Figure 3.**
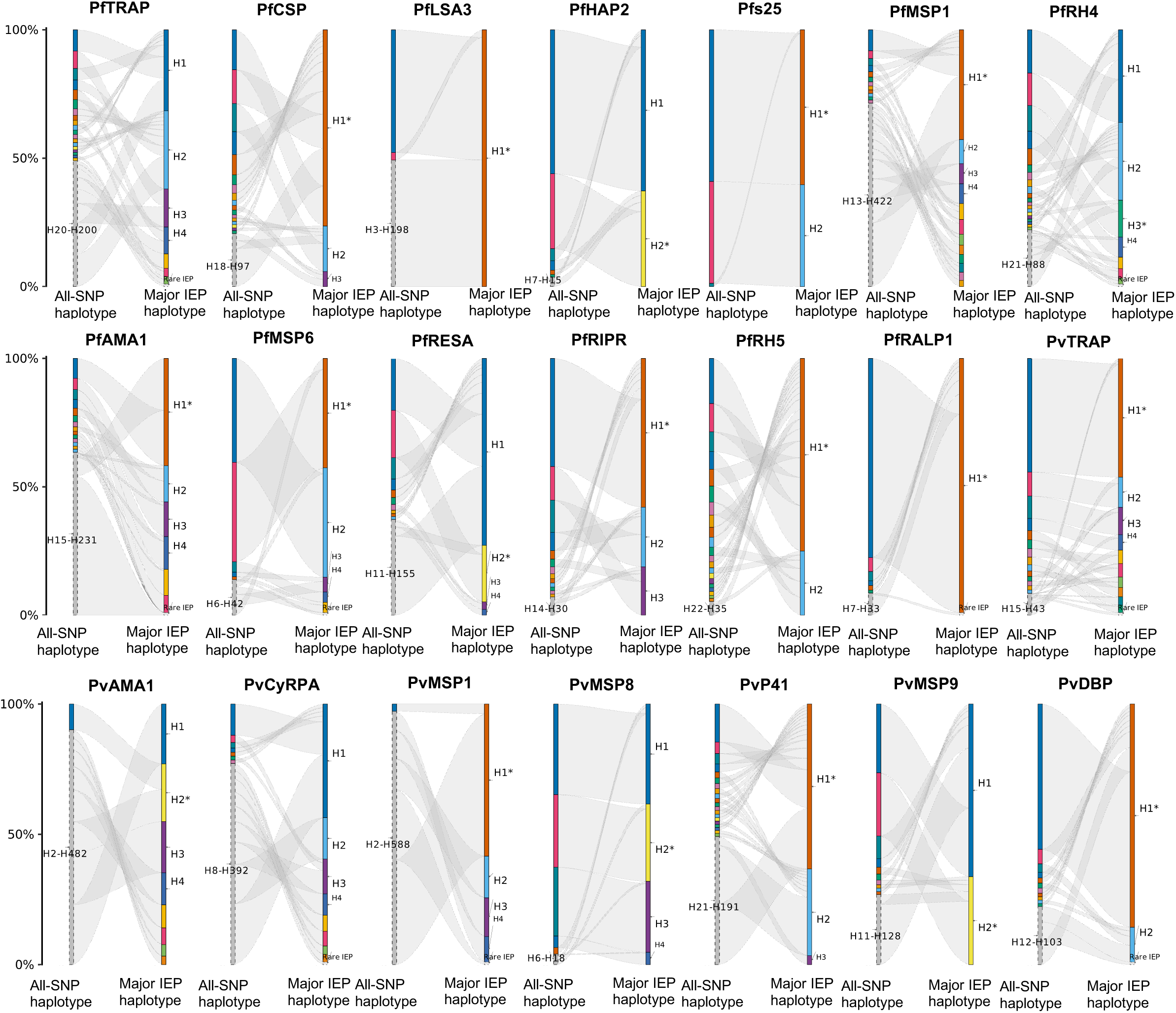
Candidate immune-escape polymorphisms collapse antigen haplotypes into putative serotypes. Alluvial plots compare full-length antigen haplotypes with putative serotypes defined by candidate immune-escape polymorphisms in PNG samples from *P. falciparum* and *P. vivax*. Diverse antigens are shown for each species. Ribbon widths indicate sample proportions and show how diverse antigen haplotypes resolve into a smaller number of putative serotypes after filtering by candidate IEPs. Asterisks indicate putative serotypes with immune-escape polymorphism profiles matching the reference strain, 3D7 for *P. falciparum* and PvP01 for *P. vivax*.

In both species, most antigen curves saturated rapidly, indicating that many all-SNP haplotypes were grouped into relatively few IEP-defined putative serotypes. This consolidation was strongest for PfCSP, PfRIPR, PvMSP9, PvDBP and PvP41, whereas PfAMA1, PfMSP6, PvTRAP, PvAMA1 and PvCyRPA showed more gradual accumulation or retained more IEP-defined serotypes, suggesting greater antigenic diversity at IEPs (**Fig. 3, Extended Data Fig. 5**). Random-forest classification identified a small number of highly-informative IEPs contributing to putative serotype discrimination within each antigen, including amino acid residues in the PfTRAP vWA/I domain, PfCSP Th3R epitope, PfAMA1 domain I and C1L region, and the Duffy receptor-binding region II and adjacent regions of PvDBP (**Extended Data Fig. 5B, Extended Data Table 1**). Together, these findings show that IEP filtering condenses extensive sequence diversity into a manageable number of putatively antigenically distinct repertoires, providing a framework for prioritising variants for multiallelic vaccine formulations in the face of extensive background genetic diversity.

### CSP C-terminal putative serotypes reveal geographic gaps in vaccine-construct representation

The clinical relevance of this antigen diversity in vaccine efficacy depends partly on how well single-strain vaccine constructs represent circulating haplotypes across transmission settings, and whether IEP-defined putative serotypes can inform formulations with broader population coverage. We focused on the CSP C-terminal region included in RTS,S and R21 vaccines, because antibodies targeting this region have been associated with functional immune responses, including complement fixation and Fcγ receptor-dependent responses^16,17^, as well as protection against clinical malaria in vaccinated African children^18,52^. The central repeat region was excluded because its diversity is largely driven by variation in repeat number and composition, which falls outside the scope of our SNP-based analysis. Having grouped antigen diversity into putative serotypes, we next estimated the geographic prevalence of the putative serotype matching the 3D7-based *P. falciparum* CSP C-terminal vaccine construct. Analogous to genome-predicted serotype prevalence studies^68^, this analysis included 11,085 field isolates with assigned CSP C-terminal serotype profiles, defining seven putative serotypes (**Fig. 3**). Putative serotype estimates revealed marked geographic heterogeneity. The 3D7 reference-like putative serotype was the most common globally, comprising 44.6% of infections, but represented only 14-39% of infections across African populations (**Fig. 4A, Extended Data Table 2**). Across parasite sampling years, 3D7-like serotype representation remained low in multiple African countries, including Kenya, Tanzania, Ghana, Mali and Burkina Faso (**Extended Data Fig. 6**). In the recent R21 phase 3 trial, vaccine efficacy varied across African sites, raising the possibility that geographical variation in vaccine-matched CSP C-terminal serotype prevalence may contribute to this heterogeneity through differences in parasite antigenic diversity^30^. Consistent with this possibility, the prevalence of the 3D7-like CSP C-terminal serotype varied across parasite populations corresponding to R21 trial sites. It ranged from 18.9% in Kilifi, Kenya, to 42.1% in Bougouni, Mali, with intermediate representation in Bagamoyo, Tanzania (25.3%; estimated using genomic data from Tanga), and at the Burkina Faso trial sites (33.3%). Its prevalence was positively associated with reported vaccine efficacy across five trial sites (Spearman’s ρ = 0.87, *P* = 0.054) (**Extended Data Fig. 7**)^30^. To estimate the number of putative serotypes needed to represent circulating CSP diversity across populations, we sequentially selected CSP haplotypes, prioritising those that contributed the greatest additional population representation across countries^69^. Estimated population representation increased substantially with two-serotype combinations and plateaued around three-serotype combinations, exceeding 90% in several settings despite marked initial country-level heterogeneity (**Figs. 4B–D**). Together, these results show that IEP-defined CSP serotypes provide a framework for comparing candidate antigen combinations across populations and identifying settings where reference-based vaccine constructs poorly represent circulating parasite diversity.

**Figure 4.**
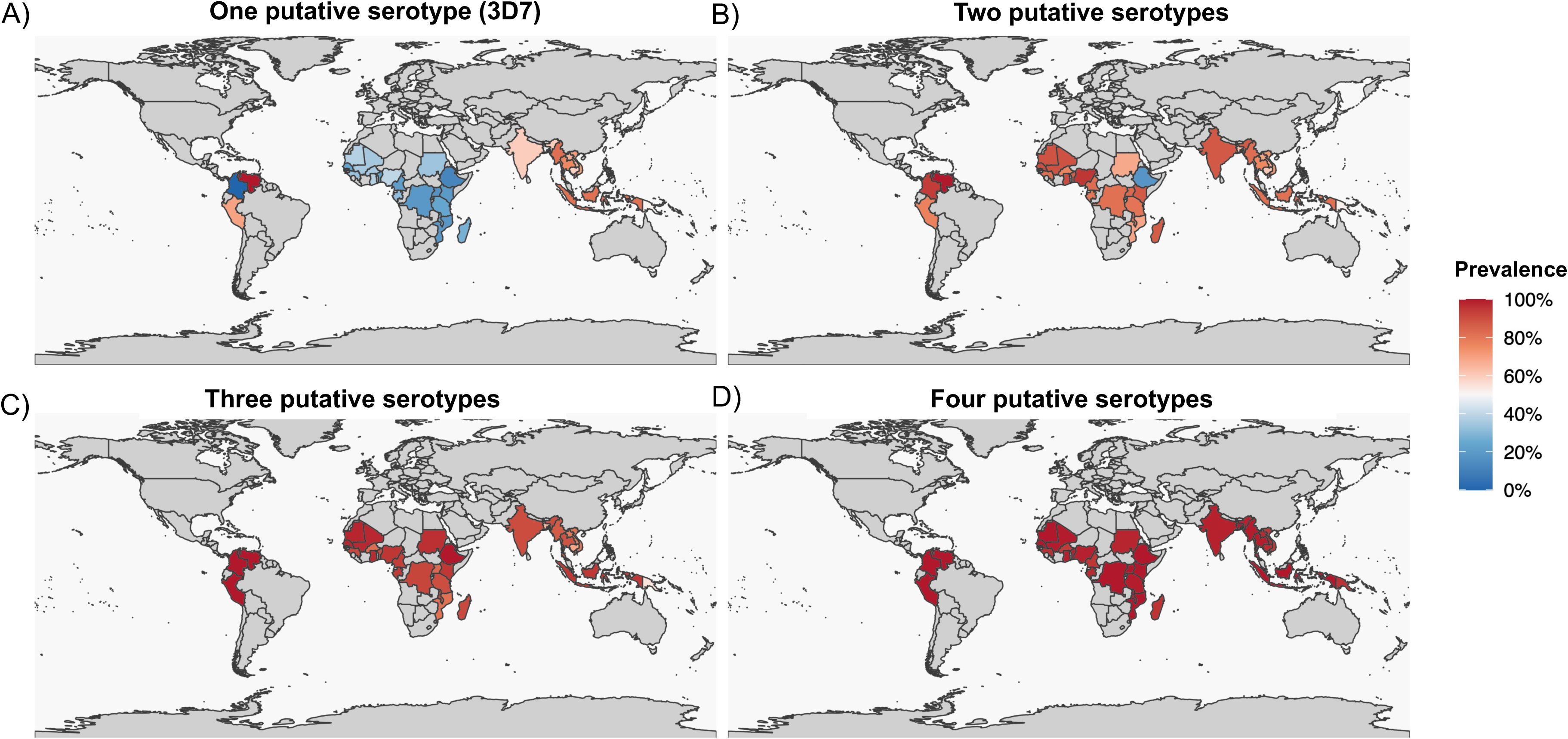
Geographic representation of putative CSP C-terminal serotypes in *P. falciparum*. Putative serotypes were defined by amino-acid combinations at the two candidate IEPs (residues 352 and 357), and their country-level prevalence was estimated from annotated *P. falciparum* polymorphisms. Maps show cumulative representation after the inclusion of **A)** one putative serotype, the globally most common 3D7 reference-like profile; **B)** two putative serotypes, after adding N352/Q357 to one serotype; **C)** three putative serotypes, after adding G352/E357 to two putative serotypes; and **D)** four putative serotypes, after adding D352/Q357 to three putative serotypes. Serotypes were added using a greedy strategy that maximised the additional cross-country representation at each step. Colours indicate cumulative representation, ranging from low (blue) to high (red); countries without data are shown in grey. Country-level sample sizes and putative-serotype prevalences are provided in **Extended Data Table 2**. Maps were generated in R using the *sf*, *rnaturalearth* and *ggplot2* packages.

### Genome-wide residue-level scoring prioritises immune-escape-like residues and genes

Permutational multivariate analysis of variance (*PERMANOVA*) identified a statistically distinct multivariate feature signature for IEPs, suggesting that these residues could be distinguished from other non-synonymous polymorphisms and used to identify IEP-like variation genome-wide. We therefore trained a positive-unlabelled random forest (*PURF*)^70^ using IEPs as labelled positives and other non-synonymous polymorphisms from whole-genome PNG samples in MalariaGEN Pf7^54^ (n=198) as unlabelled sites. The model assigned site-level immune-escape scores to 26,455 non-synonymous sites across 3,760 genes, which were summarised at the gene level to prioritise 61 candidate genes outside the positive training set with at least one high-scoring IEP-like site (*PURF* score >0.925), including PF3D7_0830500 (TryThrA), PF3D7_0831100 (SURF8.1) and PF3D7_0508000 (P38) (**Extended Data Table 3**). Consistent with the preceding targeted-antigen findings, variable-importance analysis identified *Tajima’s D* in the PNG population, relative solvent accessibility (RSA) and predicted B-cell epitope scores as major predictors distinguishing IEPs from other non-synonymous polymorphic sites (**Fig. 5**). Permutation analysis further showed that PNG-specific *Tajima’s D* contributed most strongly to the classification of labelled IEPs, with additional contributions from structural and immunological features (**Fig. 5**). As an internal negative control, we assessed non-synonymous SNPs in 108 housekeeping genes identified from the *P. falciparum* 3D7 genome annotation; none contained high-scoring IEP-like sites (*PURF* score ≥ 0.80). Among the 61 prioritised candidate IE genes, 10 overlapped with gene list identified in our independent WGS-based analysis of unusually high within-host allele turnover relative to between-host variation in a Malawi cohort^71^, representing a 2.1-fold enrichment over random expectation (one-sided Fisher’s exact test, *P*=0.018). Despite differences in the populations and variant sets analysed, five high-scoring IEP-like residues were also identified in the independent analysis^71^, spanning across four genes: TryThrA (amino acids 426), SURF8.1 (amino acids 15), PF3D7_1201400 (amino acids 424 and 479) and P38 (amino acids 69) (**Extended Data Table 3)**. We did not perform an equivalent genome-wide analysis for *P. vivax* because publicly available WGS data from PNG remain insufficient for a comparable analysis.

**Figure 5.**
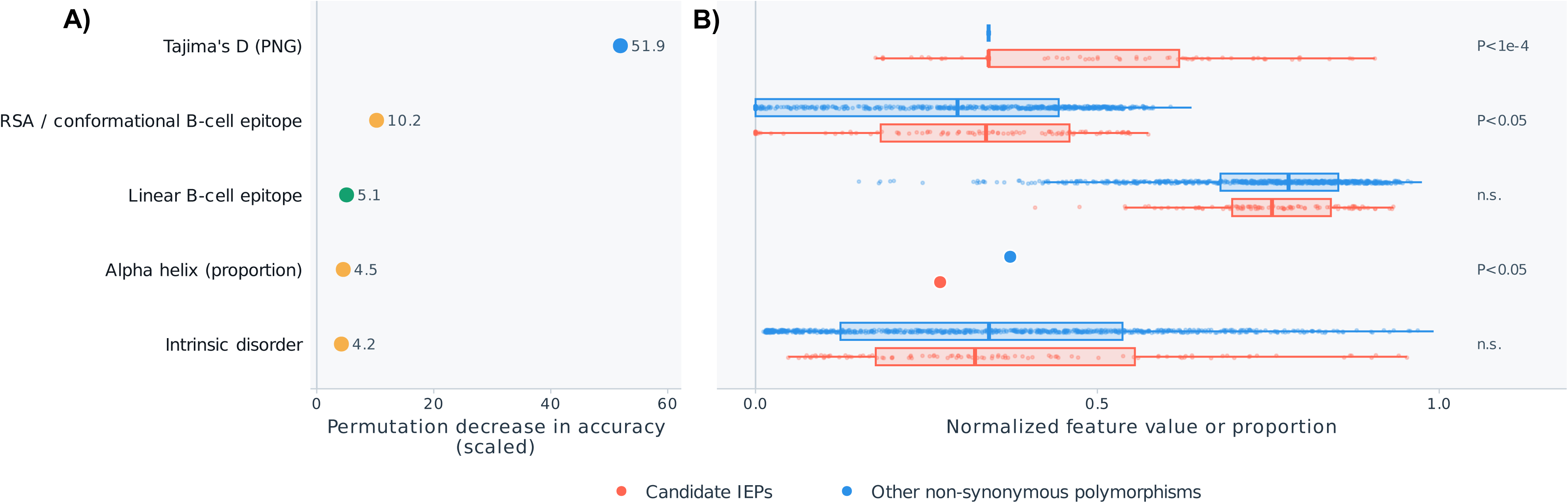
Residue-level machine learning prioritises immune-escape-like polymorphisms genome-wide. Candidate immune-escape polymorphisms (IEPs) were used as labelled positives in a positive-unlabelled random forest trained against other non-synonymous polymorphisms from Papua New Guinea samples in MalariaGEN dataset. **A)** permutation-based feature importance showing the decrease in classification accuracy after each residue-level predictor was permuted. **B)** feature distributions for IEPs compared with other low-scoring non-synonymous polymorphisms. Continuous features are shown as normalised values, and binary features as proportions. Nominal *P* values were calculated using Wilcoxon rank-sum tests for continuous features and Fisher’s exact tests for binary features.

## Discussion

*Plasmodium* parasites evade host immunity partly through variations in immune-targeted surface antigens. Yet genetic diversity occurs due to other natural evolutionary processes in addition to selection due to immune escape. Variants can also be shaped by neutral processes, selective pressures associated with antimalarial drug use^48,72^, transmission in different host populations^46,73,74^ and mosquito vector species^75–77^, and environmental factors such as transmission intensity^78^. Identifying immune-relevant variants and distinguishing them from other types of genetic variation is therefore central to vaccine design, as these variants may contribute to allele-specific immunity and breakthrough infections that limit naturally acquired and vaccine-induced protection^5,10^. By sequencing 34 Pf and 15 Pv antigens in repeated natural infections captured in longitudinal PNG paediatric cohorts we have identified changes in *P. falciparum* and *P. vivax* antigen variants associated with progression to clinical malaria. This enables clear separation of a restricted candidate escape signal from broader background variation.

Across 34 *P. falciparum* and 15 *P. vivax* antigens, we identified 80 and 292 IEPs, respectively. Well-characterised *P. falciparum* antigens provided internal benchmarks: our method recovered 11 of 15 previously implicated immune-escape positions in AMA1 and 2 of 6 CSP positions potentially associated with vaccine breakthrough in African settings, including residues in the AMA1 C1L hydrophobic pocket and CSP Th2R/Th3R regions^3,4,31,79^. The lower CSP overlap is not unexpected because the six benchmark residues were evaluated as a linked haplotype in sieve analyses of the 3D7-based RTS,S vaccine in African trials^3,4,31,79^, whereas our residue-level analysis captured naturally acquired immunity in PNG children. In contrast, no IEPs were identified in highly repetitive *P. falciparum* antigens such as MSP2 and DBLMSP1, where antigenic variation may arise through mechanisms not captured by the SNP-based method, including repeat-length or structural variation^80,81^. Together, these findings show that our framework recovers established immune-relevant polymorphic sites and identifies previously uncharacterised IEPs, providing a scalable foundation for future analyses incorporating additional forms of genetic variation, and expansion of the platform to other countries.

IEP density was highest in blood-stage antigens, particularly invasion ligands repeatedly exposed to antibodies during erythrocyte invasion. In contrast, several pre-erythrocytic and mosquito-stage transmission antigens, including PfSTARP, Pfs48/45, PfsCHT1 and PvP28, showed few or no IEPs despite detectable sequence diversity. This stage-specific IEP density is consistent with repeated exposure of blood-stage antigens to antibody-mediated selection^13,41^. It also supports considering the frequency and geographic distribution of antigen variants in target populations^39,82^ alongside measurements of allele-specific efficacy^31^ when prioritising vaccine antigens.

Conserved antigens offer a complementary vaccine strategy. CyRPA and TRAMP, components of the *P. falciparum* PTRAMP–CSS–Ripr–CyRPA–RH5 (PCRCR) invasion complex^61,83^, had no detectable IEPs, and while IEPs in RH5 were confined to its N-terminal disordered region, consistent with the strong functional constraints at the Basigin-binding interface^60^. Together with evidence that antibodies targeting PCRCR component can be protective and synergistic^83^, these findings support conserved invasion machinery as a potential source of strain-transcending vaccine targets, complementing highly polymorphic antigens for which multiallelic formulations may be beneficial^13,45,51^. Supporting this strategy, our previous study of *P. falciparum* antigens in naturally exposed PNG children found that antibody responses to the highly diverse antigens under balancing selection, such as AMA1, were less durable and less strongly associated with protection than responses to more conserved antigens, including MSP3, MSP7 and TRAMP^84^. Similarly, antibody responses to PvRBP2b and PvRON2 were strongly associated with protection than responses to PvDBP and PvAMA1^85,86^, paralleling the absence of IEPs in PvRBP2b and their presence in PvDBP and PvAMA1. At the structural level, PfMSP7, PfTRAMP, PvRBP2b combined above-species-average α-helical content with few or no IEPs, suggesting a testable association between secondary-structure composition, low predicted immune-escape potential and durable protective antibody response^84^.

IEPs were associated with, but not adequately predicted by, overall sequence diversity. Some antigens with modest nucleotide diversity, such as PfMSP4 and PvP41, exhibited relatively high IEP density, whereas more diverse antigens such as Pfs230 and PvRBP2b had few or no IEPs. Instead, IEPs exhibited a combination of immunological, physicochemical, structural and population-genetic features that distinguished them from other background non-synonymous polymorphisms. They were enriched in predicted conformational B-cell epitopes, structurally exposed residues, and regions with fewer α-helices, and occurred in immunodominant or receptor-binding regions. Among these features, population-genetic signatures consistent with balancing selection, particularly *Tajima’s D*, emerged as the strongest predictor of candidate IEP classification. Given the central role of antibodies in naturally acquired and vaccine-induced malaria protection, these findings support antibody-mediated recognition as an important contributor to the inferred escape signal^84,87^, although our approach does not exclude T-cell-mediated selection. Accordingly, *Tajima’s D* was interpreted alongside structural, physicochemical, and immunological features rather than as a stand-alone marker of immune escape^25,39,43,44^. Despite differences in invasion biology between *P. falciparum* and *P. vivax*, this convergence suggests a shared molecular signature: immune escape is favoured where amino acid changes can alter immune recognition without disrupting essential antigen function^88^. Together, these findings provide a basis for genome-wide predictions of IEPs and antigen genes likely to mediate breakthrough infection.

Despite these shared features, some species-specific differences were also observed. CyRPA showed contrasting patterns between species: PvCyRPA contained IEPs, whereas PfCyRPA did not, consistent with previous evidence of extensive diversity and balancing selection in PvCyRPA^39^. This contrast suggests that orthologous antigens may experience different functional constraints or immune selection pressures across different *Plasmodium* species^61,83,89^. However, direct comparisons between *P. falciparum* and *P. vivax* orthologues require caution, as species-specific differences in exposure, relapse biology and the acquisition of immunity may shape immune selection on antigen variants^90,91^.

IEP-defined serotypes translate residue-level immune escape signal into a vaccine-design framework. Hundreds of full-length haplotypes were grouped into fewer putative serotypes, indicating that much of the observed sequence diversity may not translate into distinct immune-recognition profiles. This distinction was particularly relevant to RTS,S and R21, as the putative serotype matching the 3D7-derived CSP C-terminal region included in these vaccines accounted for 44.6% of global infections but only 14–39% across African settings where they are being deployed. Its geographically matched prevalence showed a positive exploratory association with reported efficacy across R21 trial sites. Hypothetical three-serotype CSP C-terminal combinations were predicted to represent more than 90% of infections in several settings. Although these estimates do not directly predict vaccine efficacy, they illustrate how immune-escape-informed serotyping could guide multivariant vaccine formulations.

Our analysis also highlights opportunities for further development. The SNP-based framework may miss immune-relevant variation arising from repeat-length changes or other structural variations. IEPs were inferred from longitudinal PNG cohorts, where co-circulation of *P. falciparum* and *P. vivax*, substantial parasite genetic diversity and repeated infections provide a valuable setting for investigating naturally acquired immune selection. However, these findings may reflect local parasite diversity and immune-selection pressures, requiring validation across other endemic regions, particularly Africa for *P. falciparum*. Furthermore, because substantial clinical immunity to *P. vivax* is acquired early in childhood, IEPs identified in young children may also be relevant to older populations, although validation across different exposure and immune histories is warranted. Although IEPs showed reproducible residue-level features, their modest effect size suggests that parasite-intrinsic features capture only part of the immune-escape signal. Furthermore, because substantial clinical immunity to *P. vivax* is acquired early in childhood^92^, IEPs identified in young children may also be relevant to older populations, although validation across different exposure and immune histories is warranted.

The contribution of host genetic variation^93^, including HLA alleles^94^, could not be assessed because cohort-level HLA data were unavailable and population-specific HLA reference data for PNG remain limited. Although antibodies are major mediators of naturally acquired protection against Plasmodium falciparum blood-stage malaria, our framework cannot distinguish antibody-mediated immune escape from other immune mechanisms. Its focus on naturally acquired clinical immunity may also make it more sensitive to variants shaped by blood-stage immunity than to those primarily involved in pre-erythrocytic or transmission-blocking immunity.

In summary, our findings reveal distinct genomic signatures of immune escape and substantial antigenic redundancy among genetically diverse *Plasmodium* antigens, confirming that extensive sequence diversity may correspond to a smaller repertoire of putative serotypes. This suggests that variation at specific immune-relevant sites, rather than overall sequence diversity, may be more informative for understanding antibody recognition and protective immunity. We define a generalisable genomic approach for identifying IEPs in *Plasmodium spp.* And potentially other human pathogens including respiratory viruses under vaccine pressure^2,8,9,88^ and bacterial surface antigens shaped by host immunity^68^. Rather than relying on within-host allele turnover alone, our approach uses longitudinally defined IEPs to identify a reproducible combination of immunological, physicochemical, structural and population-genetic features associated with immune escape. Although *Tajima’s D* was among the strongest population-genetic correlates, no single feature was sufficient to identify immune escape, highlighting the value of integrating complementary features. This creates a basis for prioritising immune-escape-like variants and antigens even where longitudinal sampling and linked clinical phenotypes are unavailable. Importantly, identifying a smaller repertoire of putative serotypes could guide the selection of antigen variants that capture circulating antigenic diversity, rather than attempting to cover every circulating sequence diversity. Experimental validation of antibody cross-reactivity and functional activity against these variants could provide a pathway towards broadly protective multivalent vaccines. Integrating this framework with whole-genome surveillance, host genetics and longitudinal immune profiling should enable more precise tracking of antigenic change under natural and vaccine-induced selection.

## Methods

### Longitudinal cohorts and sample selection

We used human blood samples and epidemiological data from three previously described longitudinal cohort studies conducted in malaria-endemic regions of PNG, comprising Mugil-1^95^ and Albinama for *P. falciparum* infections^91^ and R03 for *P. vivax* infections^92^ (**Extended Data Fig. 1)**. Participants in all studies were monitored through both active surveillance (scheduled visits) and passive case detection (symptomatic presentations), thereby capturing symptomatic and asymptomatic infections over extended follow-up periods. For targeted long-read sequencing, we selected pairs of consecutive parasite-positive samples from the same child, collected 14–200 days apart, to reduce the likelihood that both samples represented persistent parasitaemia from the same blood-stage infection. *P. falciparum*-positive samples were selected from Mugil-1 and Albinama if archived DNA and clinical metadata were available, yielding 518 samples from 243 children: 253 from Mugil-1 and 265 from Albinama, including 198 symptomatic and 320 asymptomatic infections. *P. vivax* samples were selected from R03 if they represented *P. vivax*-only infections with parasite density ≥500 copies/µL; samples with concurrent *P. falciparum* infection and children without febrile episodes across the sampling period were excluded. The final *P. vivax* dataset comprised 603 samples from 126 children, including 274 symptomatic and 329 asymptomatic infections. Symptomatic infections were defined as febrile episodes with parasite density above the cohort-specific median for *P. falciparum*, or >500 copies/µL for *P. vivax*; asymptomatic infections were parasite-positive episodes without fever. Full cohort characteristics are provided in **Supplementary Note 1**.

We selected 34 *P. falciparum* and 15 *P. vivax* genes for targeted long-read sequencing based on their roles in host immune interaction, erythrocyte invasion, protective immunity in naturally exposed populations or vaccine development^13,25,38,39,96^ (**Supplementary Table 2**). The panel comprised well-characterised genes implicated by previous studies in host immune interactions and vaccine development, including merozoite surface proteins, erythrocyte-binding ligands, invasion-complex components, pre-erythrocytic antigens and transmission-stage antigens. Conserved invasion-complex components and selected transmission-stage proteins were retained as internal low-escape reference targets to assess specificity of candidate immune-escape signals. Collectively, these targets span proteins implicated in immune recognition, immune evasion or parasite-host interactions, several of which show extensive population-level polymorphism and signatures of host-mediated selection in PNG and other endemic populations^39,82^.

### Probe and primer design, library preparation, and Oxford Nanopore sequencing

For *P. falciparum*, we used a non-PCR-based hybridisation-capture strategy to enrich 34 genes from sequencing libraries. Using *Probe-Maker*, an open-source tool developed in-house to generate 120 nucleotide base-pairs (bp) reverse-complement probes at 500-750 bp intervals across conserved regions of the genome. *Probe-Maker* incorporates automated BLAST^97^ searches to ensure specificity against human DNA, other *Plasmodium* species and non-target regions of the *P. falciparum* genome (**Supplementary Note 2, Extended Data Fig. 2**). The *Probe-Maker* source code is available on https://github.com/myonaung/Probe-Maker. The full probe set is provided in **Supplementary Data 1**. For *P. vivax*, lower parasite densities favoured a multiplex PCR strategy over hybridisation capture. We therefore designed primers using *PrimerPlex*^98^ and organised them into three multiplex primer pools. The first primer pool amplified 1.7-kb gene fragments, whereas the second and third pools targeted longer 4.3-kb fragments. These primers incorporated Oxford Nanopore Technologies (ONT) overhang sequences at their 5′ ends, and target genes were grouped into size-based amplification pools (**Supplementary Note 2, Supplementary Table 3**). For both *P. falciparum* and *P. vivax*, libraries were prepared using the ONT SQK-LSK109 ligation kit and barcoded using EXP-PBC001 or EXP-PBC096 following a protocol optimised for low-input, field-collected samples. Sequencing for both *P. falciparum* and *P. vivax* amplicons was performed on MinION devices (R9.4.1 or R10.4 flow cells) for 48 hours (**Supplementary Note 2, Supplementary Table 1**). Detailed sequencing protocols for *P. falciparum*^99^ and *P. vivax*^100^ are available on protocols.io, respectively. Samples from each batch were assessed using a High Sensitivity D5000 ScreenTape assay on an Agilent TapeStation system (Agilent Technologies; Cat. no. 5067-5592) to verify amplicon size profiles before pooling for sequencing.

### Sequencing data processing and variant calling

Raw ONT reads were base-called and demultiplexed using *Guppy v5.0.15* (GPU mode) with default parameters and a minimum base call quality of Q40 and aligned to the *P. falciparum* 3D7 v3 and *P. vivax* PvP01 v1 reference genomes using *minimap2*^101^. For *P. falciparum*, read mapping, variant calling, filtering, and haplotype phasing were automated using a custom workflow (**Extended Data Fig. 3**). For *P. vivax*, variants were called in targeted antigen regions using *Clair3*^102^. Variants were filtered using *VCFtools* and *BCFtools*^103^, retaining only sites with Phred quality ≥20. Across both species, samples were excluded if >50% of targeted genomic positions had <10× coverage, and individual antigens were removed if >50% of their genomic coordinates fell below the same threshold. Final variant calls were converted to antigen-specific FASTA sequences using the *BCFtools* consensus function. Singleton single-nucleotide polymorphisms (SNPs), observed only once in the dataset, were removed to minimise potential sequencing artefacts associated with Oxford Nanopore reads. Synonymous variants were also excluded because they do not alter amino-acid sequences and are therefore unlikely to contribute to immune escape. Full computational details and parameter settings provided in **Supplementary Note 3**.

### MalariaGEN Plasmodium global dataset and data quality control

Whole-genome sequence data from 16,136 *P. falciparum* and 1,895 *P. vivax* isolates were obtained from the MalariaGEN Pf7^54^ and Pv4 projects^55^. Samples were sequenced on Illumina short-read platforms at the Wellcome Sanger Institute (UK) and the Broad Institute (USA) using multiple library-preparation, DNA-extraction and enrichment workflows. Variant discovery and genotype calling were initially performed by MalariaGEN using *GATK v4* best practices^104^. We applied additional in-house processing and quality filters to the released MalariaGEN variant data. Analyses were restricted to high-quality SNPs on the 14 nuclear chromosomes, excluding indels and variants in hypervariable, subtelomeric and internal *var* gene family regions^25,39^. For both species, multiplicity of infection (MOI) was estimated using *DEploid*^105^, and samples with MOI > 1 were phased using *WhatsHap*^106^ and *SHAPEIT4 v4.2*^107^. Analyses were restricted to monoclonal samples, retaining 11,085 *P. falciparum* and 881 *P. vivax* isolates in the final variant-calling format (VCF) file (see **Supplementary Note 4** for additional details). Genes of interest were extracted by their genomic coordinates. Samples with excessive ambiguous base calls were removed, singleton SNPs were reverted to the reference allele as potential artefacts, and only the major allele was retained at each SNP position in mixed infections. Filtered gene sequences were exported in FASTA format with open reading frames preserved and used as input for our population-genetics software, *VaxPack*^25,39^.

### Identification of candidate immune-escape polymorphisms and defining putative serotype

Candidate immune-escape polymorphisms (IEPs) were identified using an antigen-specific Bayesian framework applied independently to each antigen (**Extended Data Fig. 4**, **Supplementary Note 5**). For each individual, translated amino-acid sequences from consecutive infections were compared site-by-site, and allele match or mismatch at each polymorphic residue was scored as a binary variable. Pairwise comparisons were grouped according to the clinical status of the second infection, so that transitions ending in symptomatic malaria represented putative immune escape events, whereas transitions ending in asymptomatic infection represented background turnover. This phenotype-based measure does not distinguish antibody-mediated from T-cell-mediated selection. Mismatch events were modelled using Bayesian mixed-effects logistic regression to estimate site-specific enrichment of allele replacement in symptomatic compared with asymptomatic transitions. The model included fixed effects for cohort (for *P. falciparum* only), the clinical status of the second infection and scaled molecular force of infection (*molFOI*)^108^ to control transmission intensity and the time between infections, together with participant-level random effects to account for repeated observations within individuals. This allowed baseline turnover to vary across polymorphic sites, permitted the effect of clinical status to differ by site and accounted for repeated infections within individuals. Posterior predictions were used to estimate the mismatch probability for each polymorphic site in symptomatic and asymptomatic transitions and to compare these probabilities with the site-specific expected background rate. Polymorphic sites were prioritised as candidate immune-escape polymorphisms (IEPs) when the posterior evidence supported higher mismatch probability in symptomatic than asymptomatic transitions and higher mismatch probability than expected background turnover. Statistical support was evaluated against null distributions generated from 10,000 simulated infection-pair datasets per antigen. Candidate sites passing these criteria were used for downstream analyses of immune-escape features, putative serotype definition and population-level serotype representation. The model was implemented in R (*v4.0.0*) using the *brms* package^109^, which interfaces with *Stan* for MCMC sampling and full methodological details, simulation procedures, and sensitivity analyses provided in **Supplementary Note 5**. The scripts are available on https://github.com/myonaung/plasmodium-iep-analysis/.

Putative serotypes were defined as groups of parasite sequences sharing identical amino-acid profiles across candidate IEP positions within each antigen, so full-length haplotypes sharing the same IEP-site profile were collapsed into the same putative serotype. The filtered PNG subsets of MalariaGEN Pf7 and Pv4 were combined with available sequences from the longitudinal PNG cohorts to reconstruct antigen haplotypes in both species. Given the central role of antibodies in naturally acquired and vaccine-induced malaria immunity, these computationally inferred groupings provide an operational representation of antibody-relevant antigenic diversity, while recognising that individual IEPs may also reflect T-cell-mediated selection. They are not experimentally validated serotypes, and individual IEPs may also reflect T-cell-mediated selection. Low-frequency IEP-defined putative serotypes contributing <1% of samples were collapsed or assigned to the nearest common serotype when they differed by no more than two amino positions. Accumulation analyses included antigens with 2–10 putative serotypes and ≤90% rare haplotypes (each occurring at <1% frequency of parasite samples). Accumulation curves were generated across 10,000 random haplotype sampling orders. To identify the IEPs contributing most strongly to putative serotype discrimination, random-forest classifiers were trained separately for each antigen using amino-acid states at IEPs as predictors and putative serotype labels as the outcome; position importance was summarised from the fitted models.

### Annotation of physicochemical, structural, immunological and population-genetic features

For both *P. falciparum* and *P. vivax*, antigen residues were annotated with immunological features (linear^110^ and conformational B-cell epitope propensity^111^), structural features (secondary structure^112^, intrinsic disorder^113^ and relative solvent accessibility^114^), population-genetic features (*Tajima’s D* and nucleotide diversity, π) and amino-acid physicochemical classes (nonpolar, aromatic, polar, negatively charged and positively charged)^115^. Sequence-based annotations were generated on the *P. falciparum* 3D7 and *P. vivax* PvP01 reference sequences and included linear B-cell epitope propensity, secondary structure and intrinsic disorder. Intrinsic disorder was predicted using *IUPred3*^113^, with residues scoring >0.5 classified as disordered. Where high-quality *AlphaFold*-predicted structures^116^ were available, conformational (3D) B-cell epitope propensity^111^ and relative solvent accessibility (RSA) were estimated from the three-dimensional models; otherwise, sequence-based accessibility and secondary-structure predictions were used^115^. Population-genetic annotations were generated using *VaxPack*, with Tajima’s *D* and nucleotide diversity (π) calculated in 50-bp sliding windows with a 5-bp step and projected onto antigen residues. These annotations were combined into a unified residue-level feature matrix for downstream comparative analyses (**Supplementary Note 5)**. Residue-level features were compared between candidate immune-escape polymorphisms and comparison site classes separately for each species. Continuous annotations, including RSA, intrinsic disorder, B-cell epitope scores and *Tajima’s D*, were summarised as means and compared using Wilcoxon rank-sum tests. Categorical or binary annotations, including secondary-structure class and epitope classification, were summarised as proportions and compared using χ² tests or Fisher’s exact tests when expected cell counts were small. IEPs and other non-synonymous variants were compared by PERMANOVA using the unified residue-level feature matrix. Continuous features were scaled, categorical features were indicator-coded, and analyses were performed with *adonis2* in *vegan* package using Euclidean distances and 1,000 antigen-restricted permutations; P values were Benjamini-Hochberg adjusted.

### Estimation of putative antigen serotype distributions

The distributions of putative antigen serotypes were estimated using antigen-specific variant profiles and Bayesian Dirichlet prevalence estimation (**Supplementary Note 6**). Antigen-specific variant profiles were defined from annotated gene-level VCFs using IEPs with identical profiles assigned to the same putative serotype. These profiles were linked to sample metadata to estimate their prevalence globally and within countries. For ranking serotypes in hypothetical vaccine combinations, samples within the same genetically defined cluster contributed one ranking unit. Prevalence was then estimated from the complete sample-level dataset, retaining all observed infections so that repeated detection of the same serotype contributed to its estimated population frequency. Single- and multi-serotype combinations were evaluated as the proportion of infections carrying at least one included serotype profile. For the global CSP analysis, filtered MalariaGEN Pf7 whole-genome sequencing data were restricted to the CSP C-terminal region included in RTS,S and R21 vaccines (amino-acid residues 288–371). The 3D7 reference profile was also added to estimate the population representation of the vaccine-matched putative serotype.

### Positive-Unlabelled Learning to identify Plasmodium genes with immune-escape-like residues

To prioritise additional *P. falciparum* genes with immune-escape-like features, we developed a residue-level positive-unlabelled random-forest framework (*PURF*)^70^ (**Supplementary Note 7**). Genome-wide nonsynonymous polymorphisms and PNG population-genetic annotations were derived from the filtered PNG subset of the MalariaGEN Pf7 WGS dataset. High-confidence candidate immune-escape polymorphisms (IEPs) were treated as labelled positives, while other nonsynonymous polymorphic residues were treated as unlabelled rather than true negatives. Each nonsynonymous polymorphic residue was annotated with immunological features, structural features and PNG-focused population-genetic features, including linear and conformational B-cell epitope propensity, secondary structure, intrinsic disorder, relative solvent accessibility and *Tajima’s D*. Site-level PURF scores were then summarised by gene, and genes containing high-scoring IEP-like nonsynonymous sites were interpreted as candidates enriched for immune-escape-like signatures in the Papua New Guinea population. Enrichment of prioritised genes among candidates from an independent WGS-based analysis^71^ was assessed using a one-sided Fisher’s exact test, with all genes containing scored nonsynonymous sites used as the background set. As an internal negative-control analysis, housekeeping genes were defined from the *P. falciparum* 3D7 genome annotation by selecting genes annotated with core cellular functions, including ribosomal, translation, proteasome, chaperone, histone, tubulin, actin, glycolytic and other central metabolic processes, while excluding genes present in the candidate IEP training set; the same site-level PURF scoring framework was then applied to these genes to assess whether high-scoring IEP-like nonsynonymous sites were depleted from this negative-control set.

## Sex and gender

This study used archived biospecimens collected from participants in previously completed longitudinal epidemiological studies in Papua New Guinea. Biological sex was recorded during the original studies, whereas gender identity and sexual orientation were not collected and therefore could not be considered in the analyses. The study was designed to investigate parasite genetic diversity and candidate immune-escape polymorphisms rather than sex-specific differences in malaria infection or immune responses. Accordingly, analyses were not stratified by sex, partly because of limited sample sizes within some cohorts and subgroups. Although sex-related differences in malaria susceptibility cannot be excluded, age, transmission intensity and exposure are generally considered important determinants of infection risk in endemic settings.

## Data availability

Data underlying the main and extended data figures and relevant tables are provided with this paper as source_data.xlsx. Additional datasets supporting the analyses are provided in Supplementary Data 1–2. All the raw sequence data generated in this study will be made available in a public repository upon publication. All other data are provided in the article and its supplementary files or from the corresponding author upon reasonable request.

## Code availability

Scripts used to analyse nonidentifiable data in this study have been made available on https://github.com/myonaung/plasmodium-iep-analysis.

## Acknowledgements

We thank all the study participants and their families in PNG. We acknowledge the efforts of the original study teams for collecting the Plasmodium clinical samples.

## Author Contributions Statement

AEB conceived the study, and MTN led the study design, developed experimental and computational workflows, performed genomic and statistical analyses, interpreted the results, and generated the figures. MTN and AEB wrote the original manuscript draft, with assistance from PB. PB contributed to experimental work, initial data processing, analysis, interpretation and manuscript revision. BB contributed to data analysis, interpretation and manuscript revision. ZR contributed to sequencing experiments. IM, STH and AEB contributed to study supervision, funding acquisition, interpretation and critical revision of the manuscript. All authors reviewed and approved the final manuscript.

## Extended Data Figure Legends

**Extended Data Figure 1.**
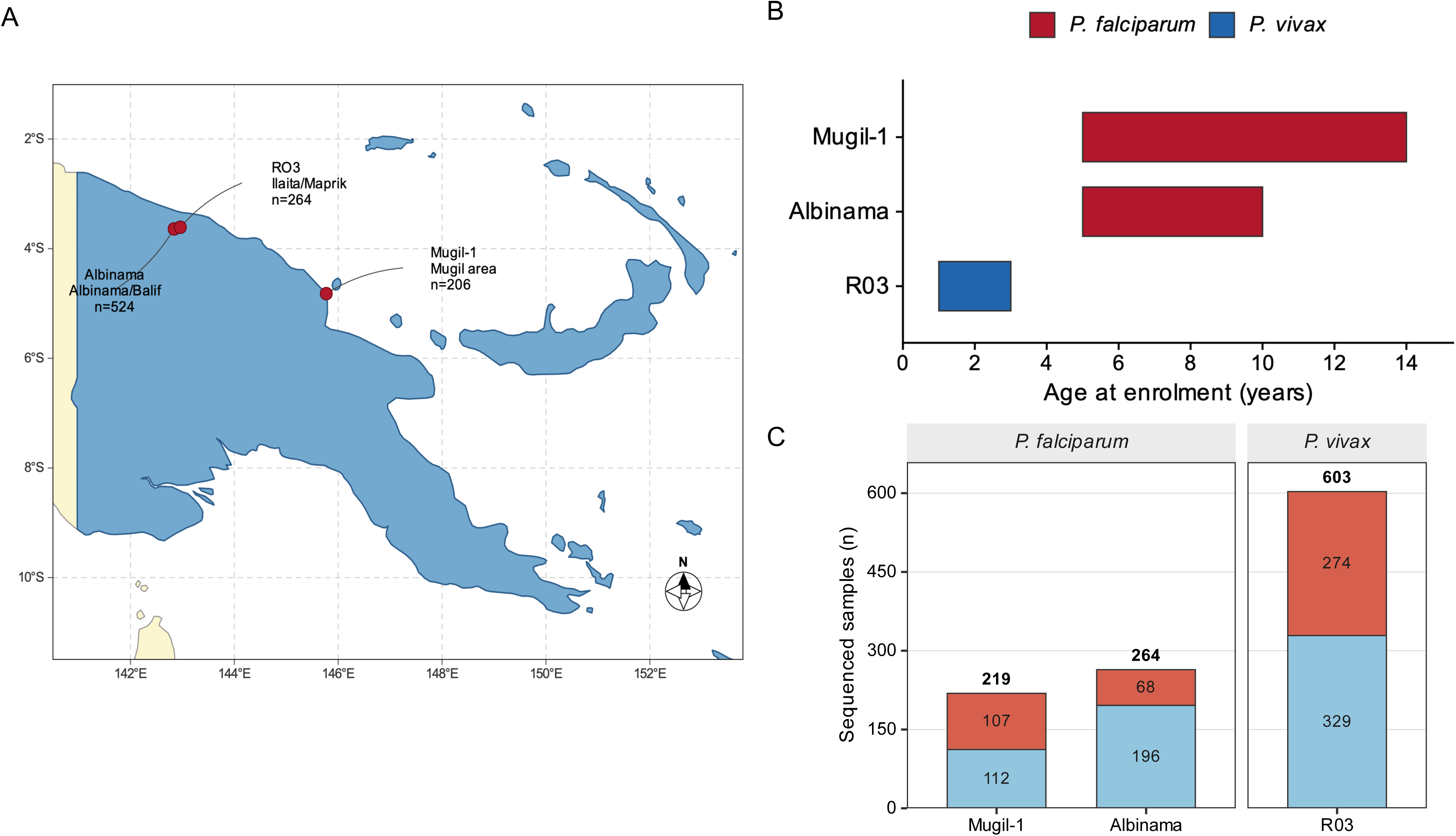
Longitudinal child cohorts from Papua New Guinea (PNG) sampled for long-read antigen sequencing of *Plasmodium falciparum* and *Plasmodium vivax*. (A) Geographic location of the three longitudinal child cohorts. Red points mark the approximate location of each study site — Mugil-1 (Mugil area, Madang Province), Albinama (Albinama/Balif, East Sepik Province) and RO3 (Ilaita/Maprik, Maprik District, East Sepik Province). Enrolled participant numbers (n) are shown for each cohort. PNG is shaded blue and neighbouring landmasses light yellow. (B) Participant age at enrolment for each cohort and horizontal bars show the median age (years) of children; whiskers span the full observed range (minimum to maximum). (C) Sequenced samples per cohort by clinical status. Stacked bars show the number of long-read sequenced samples sequenced by each cohort, partitioned into symptomatic (red) and asymptomatic (blue) infections; panels group cohorts by parasite species (*P. falciparum*: Mugil-1, Albinama; *P. vivax*: RO3). The map was generated in R using *sf*, *rnaturalearth* and *ggplot2* packages.

**Extended Data Figure 2.**
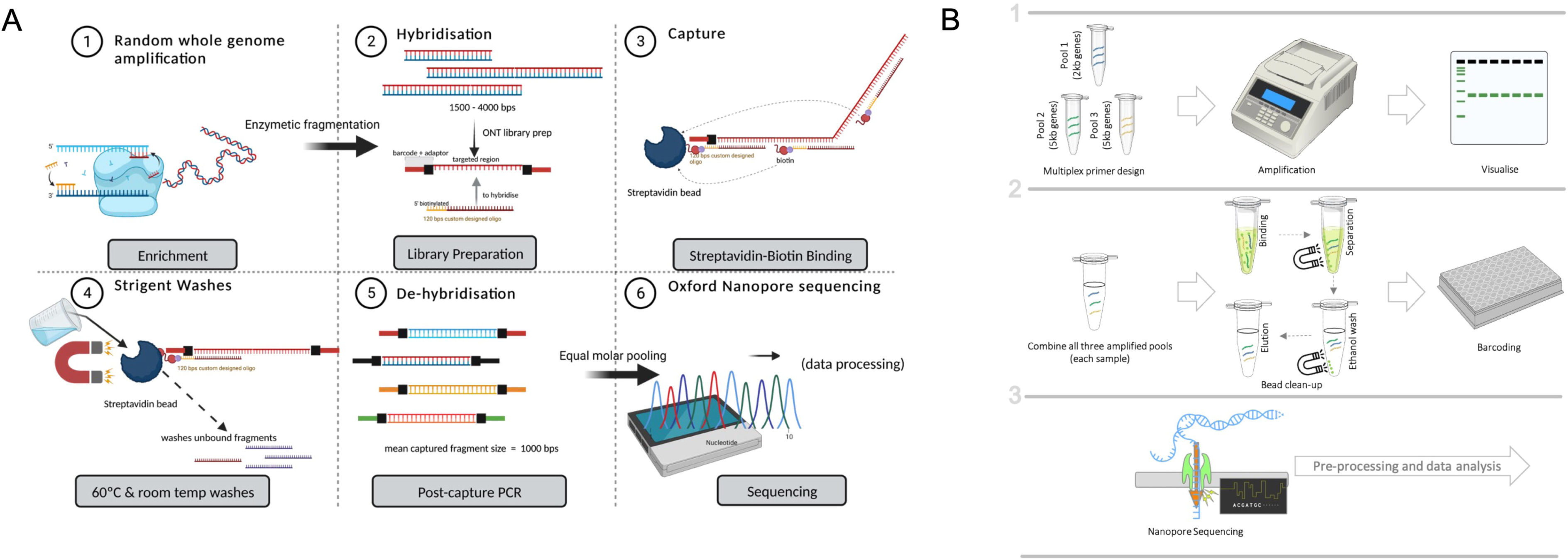
Targeted long-read sequencing workflows for *P. falciparum* and *P. vivax* antigen loci. (A) Hybridisation-capture long-read sequencing workflow for *P. falciparum*, combining biotinylated-probe capture with long-read nanopore amplicon sequencing to genotype 34 antigen genes from field samples, shown in six steps: (1) host-depleted parasite DNA undergoes random whole-genome amplification and enzymatic fragmentation (1,500–4,000 bp); (2) ONT library preparation with barcodes/adaptors, with 120-bp 5′-biotinylated custom oligos prepared for hybridisation; (3) capture of targeted fragments on streptavidin beads via streptavidin–biotin binding; (4) stringent 60 °C and room-temperature washes to remove unbound off-target fragments; (5) de-hybridisation and post-capture PCR; and (6) pooling for Oxford Nanopore sequencing and downstream data processing. (B) Multiplex-PCR amplicon workflow for *P. vivax*, shown in three stages: (1) multiplex primer across three pools (Pool 1 ∼1.7 kb; Pools 2.1 and 2.2 ∼4.3 kb) for PCR amplification and gel visualisation; (2) pooling of the amplified products per sample, *AMPure* bead clean-up and barcoding; and (3) Oxford Nanopore sequencing followed by pre-processing and data analysis.

**Extended Data Figure 3.**
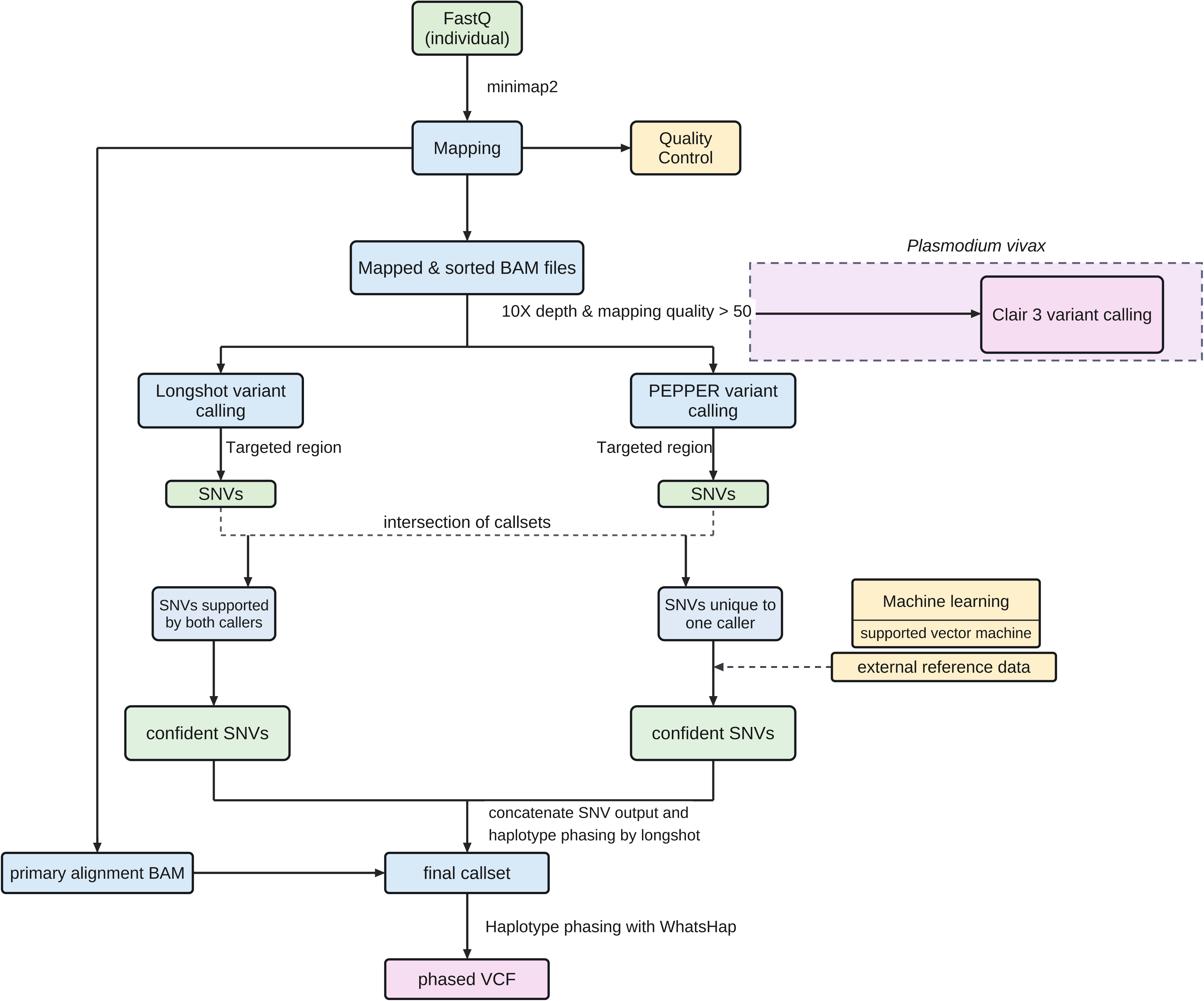
Analytical framework used in this study for single-nucleotide variant (SNV) discovery. Workflow used to identify high-confidence SNVs from hybridisation-capture amplicon sequencing. Quality-filtered reads were aligned to reference antigen sequences; variants were inferred using complementary variant-calling approaches, and concordant, well-supported SNVs were retained for downstream diversity and immune-escape analyses.

**Extended Data Figure 4.**
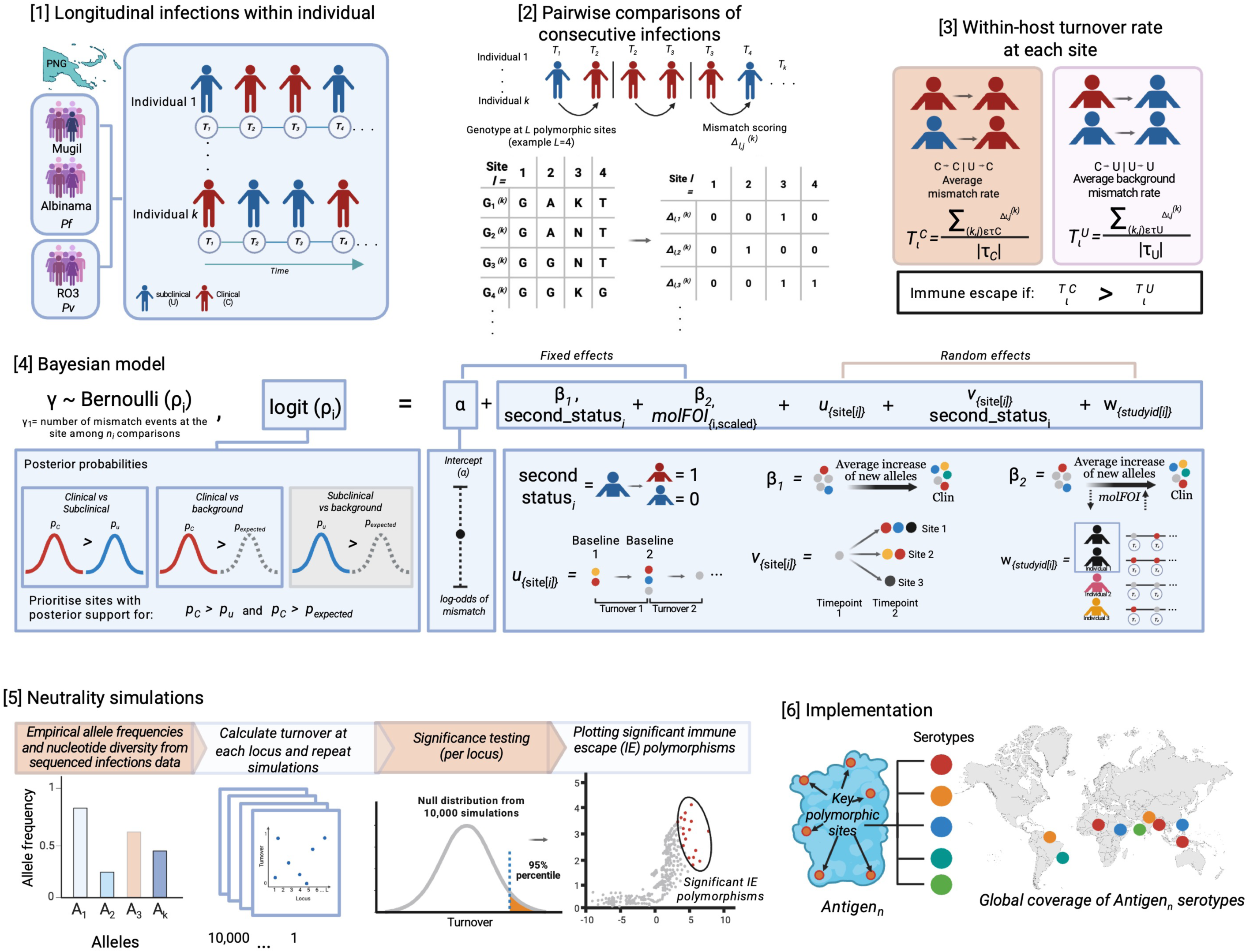
Overview of the within-host turnover framework used to identify candidate immune-escape polymorphisms. The analysis used longitudinal infection data from children in the PNG cohorts to identify amino acid sites that changed between temporally ordered infection pairs within the same individual. For each pair of infections, variants were scored as matched or mismatched, and site-specific turnover was compared between transitions ending in symptomatic infection and those ending in asymptomatic infection. A Bayesian mixed-effects model was used to estimate whether turnover at each site was higher before symptomatic infections, while accounting for available metadata such as molecular force of infection (molFOI) and repeated observations from the same individual. Neutrality simulations were used to compare observed turnover with the background turnover expected under allele-frequency patterns alone. Sites with strong posterior support for higher symptomatic turnover and stronger signal above background mutations (noise) were prioritised as candidate immune-escape polymorphisms (IEPs). Candidate sites were then used to define putative antigen serotypes and project serotype coverage in global parasite populations.

**Extended Data Figure 5.**
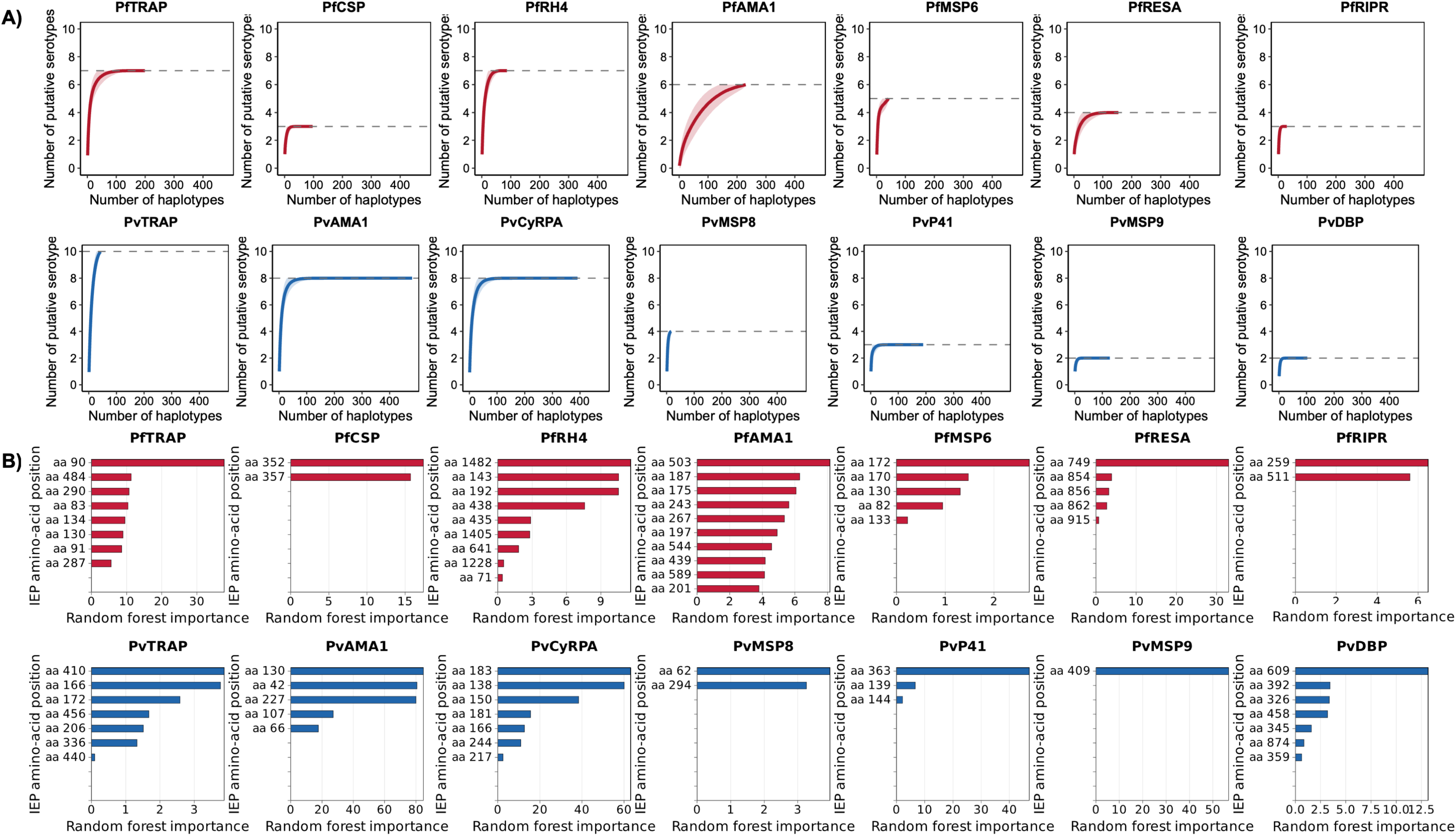
Haplotype reduction and IEP positions defining putative serotypes. **A)** Accumulation curves showing the number of putative serotypes detected as full-length antigen haplotypes are progressively sampled for *P. falciparum* and *P. vivax* antigens. Solid lines show the mean across random sampling orders, shaded regions indicate ±1 s.d., and dashed lines mark the total number of putative serotypes. Antigens with more than two putative serotypes are shown. Rapid plateaus indicate that diverse full-length haplotypes collapse into a limited number of IEP-defined putative serotypes. **B)** Random forest importance of candidate immune-escape polymorphism (IEP) positions for discriminating putative serotypes within each antigen, where higher values indicate amino-acid positions whose residue variation contributes more strongly to distinguishing one IEP-defined serotype profile from another.

**Extended Data Figure 6.**
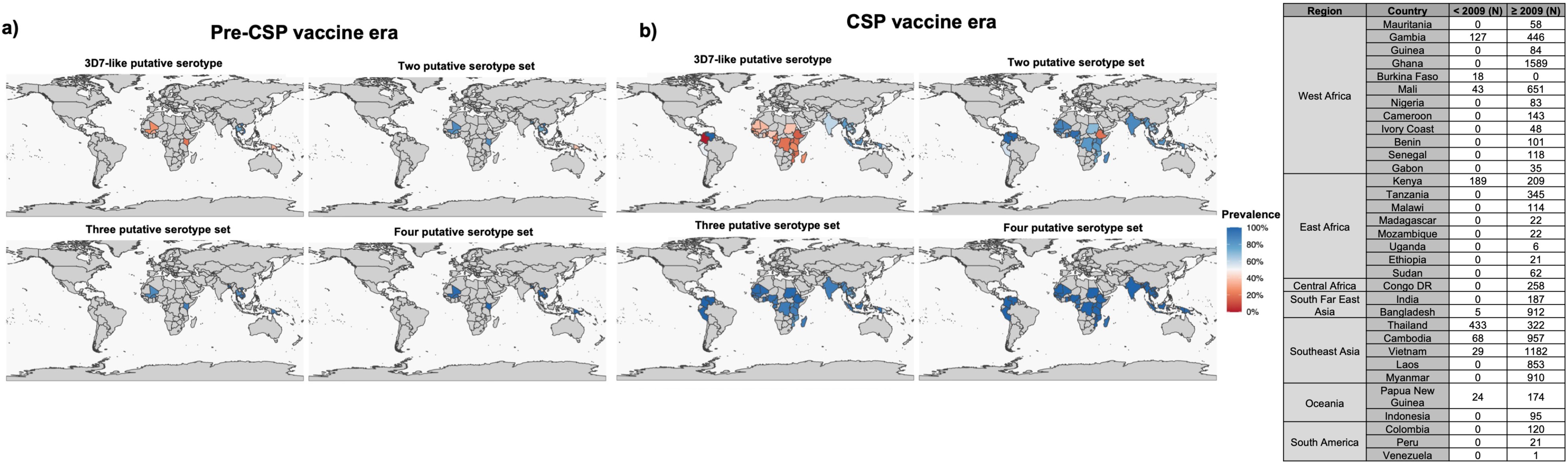
Sampling-corrected geographic representation of putative CSP C-terminal serotype profiles across two vaccine eras. The map shows a country-level, cluster-adjusted representation of immune-escape-defined putative serotype profiles for the P. falciparum CSP C-terminal region, with clonal-cluster correction for the over-representation of closely related infections. (A) Pre-CSP vaccine era (before 2009) and (B) CSP vaccine era. Each panel shows the most frequent single 3D7-like putative serotype, and the cumulative representation of the top two-, three- and four-serotype sets (representation = proportion of isolates whose antigen profile matches at least one profile in the selected set). Country colour denotes posterior representation on a diverging scale from red (low, 0%) to blue (high, 100%); countries without sufficient callable data are left uncoloured. In both eras, the 3D7-like profile shows geographically heterogeneous representation that is lower in several African settings, whereas adding further putative serotypes progressively increases geographic coverage. The map was generated in R using *sf*, *rnaturalearth* and *ggplot2* packages.

**Extended Data Figure 7.**
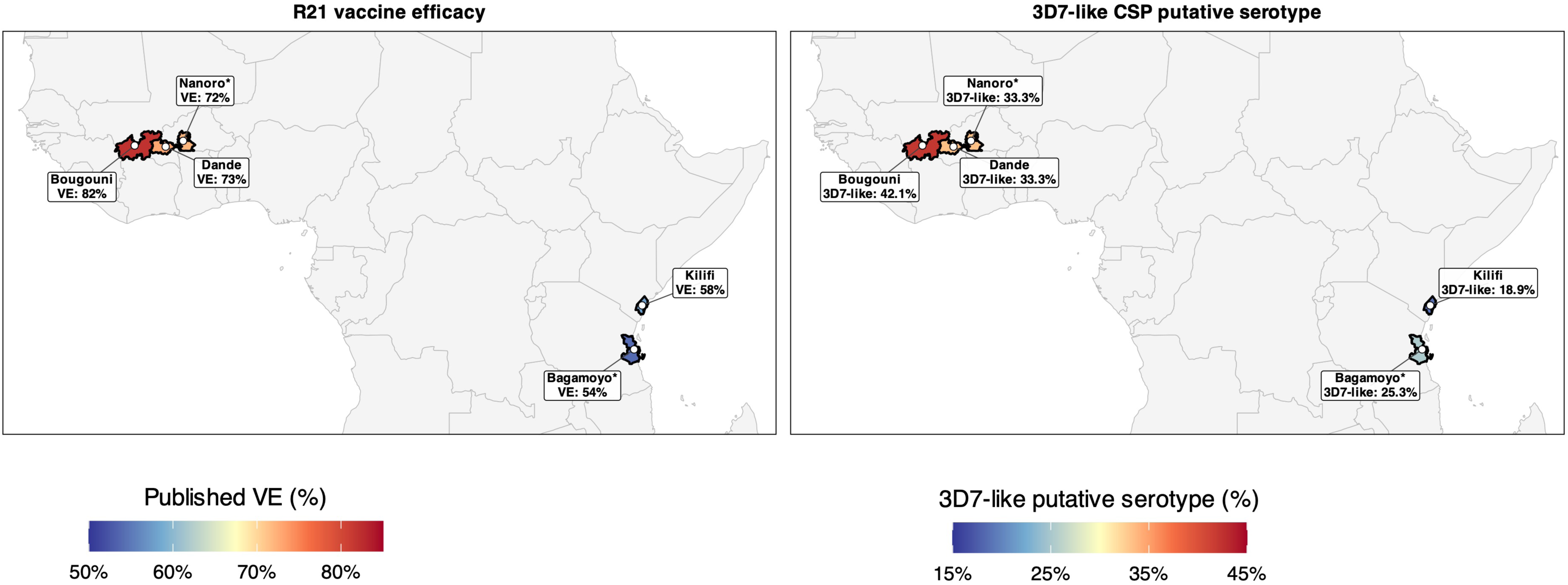
R21/Matrix-M vaccine efficacy and representation of the 3D7-like CSP C-terminal putative serotype across phase 3 trial sites. The left panel shows vaccine efficacy against all clinical malaria episodes at five R21/Matrix-M phase 3 trial sites. Vaccine efficacy (VE) was calculated as one minus the incidence-rate ratio between the R21 and control groups, with incidence rates defined as the number of clinical malaria episodes divided by the total follow-up time in each group. The right panel shows the proportion of infections carrying the 3D7-like putative serotype across IEP positions in the CSP C-terminal vaccine region. Trial sites were matched to MalariaGEN sampling populations at the same country and administrative level where available; asterisks denote sites assigned the nearest available within-country population. Across the five sites, 3D7-like putative-serotype representation was positively associated with reported vaccine efficacy (Spearman’s ρ = 0.87, *P* = 0.054). The map was generated in R using *sf*, *rnaturalearth* and *ggplot2* packages.

