## Supplementary Notes for "Genomic signatures of immune escape identify shared antigenic profiles among *Plasmodium* antigens"

#### Supplementary Note 1. Cohort and Sampling details

Clinical samples were selected from three longitudinal paediatric malaria cohort studies conducted in Papua New Guinea (**Extended Data Fig. 1**): Mugil-1 in the Mugil area of Madang Province[1], and the Albinama[2] and R03 cohorts in Maprik District, East Sepik Province[3]. In these cohorts, children were followed prospectively through repeated malaria exposure, enabling comparison of temporally separated infections within the same individual. The source cohorts comprised 206 children in Mugil-1, 524 children in Albinama and 264 children in R03. The original studies were conducted by the Papua New Guinea Institute of Medical Research (PNGIMR) and collaborating institutions and have been described previously[1–3]. Ethics approval was granted, as applicable, by the Papua New Guinea Institute of Medical Research Institutional Review Board, the Medical Research Advisory Council of Papua New Guinea and the Walter and Eliza Hall Institute of Medical Research Human Research Ethics Committee, as reported in the original studies[1–3]. Use of archived DNA samples for the present immune-escape analyses was additionally approved by the Deakin University Human Research Ethics Committee (No. 2023-219).

The three cohorts captured repeated malaria infections in children from distinct transmission settings. Mugil-1 enrolled 206 school-aged children aged 5-14 years from a high-transmission setting in Madang Province, where children experienced approximately 10 *P. falciparum* infections per child per year. Albinama enrolled 524 children aged 5-10 years in a moderate-transmission area of East Sepik Province, where children experienced fewer than one *P. falciparum* infection per child per year. The R03 cohort enrolled 264 younger children aged 1-3 years in Maprik District, East Sepik Province, and followed them for 69 weeks between 2006 and 2007 using fortnightly active morbidity surveillance, eight-weekly cross-sectional blood sampling and passive case detection through sentinel health clinics. Across cohorts, infection status and clinical presentation were determined using microscopy, rapid diagnostic testing and species-specific molecular assays according to the original study protocols. This design distinguished symptomatic from asymptomatic infections and enabled comparison of parasite antigen variation between temporally separated infections within the same child.

*P. falciparum*-positive samples were selected from the Mugil-1 and Albinama longitudinal cohorts for targeted long-read amplicon sequencing of antigen loci. Eligible samples had confirmed *P. falciparum* infection, sufficient archived DNA for library preparation, and longitudinal metadata permitting classification by clinical status. Temporally separated infections were required to be at least 14 days apart to reduce the likelihood of comparing persistent parasitaemia from the same blood-stage infection. Where possible, samples were selected from individuals with repeated infection observations, enabling within-host comparison of parasite antigen haplotypes over time. The final *P. falciparum* sequencing set comprised 483 samples from 235 children: 219 samples from Mugil-1 and 264 samples from Albinama. Mugil-1 included 112 asymptomatic and 107 symptomatic samples, while Albinama contributed 196 asymptomatic and 68 symptomatic samples. Participant age at enrolment in the final *P. falciparum* dataset ranged from 4.8 to 13.8 years (median, 8.5 years). Sampling days ranged from day -30 to day 231 relative to the cohort time scale (median, 57 days). Parasite density ranged from 500 to 422,903 parasites/µL (median, 778 parasites/µL). Sequencing was performed across multiple nanopore sequencing batches, including pilot and production runs, using EXP-PBC001 and EXP-PBC096 barcode kits (**Supplementary Table 1**).

For *P. vivax*, R03 cohort samples were selected from *P. vivax*-positive observations with sufficient parasite density and longitudinal pairing information. Eligible samples had a single infection or a dominant *P. vivax* infection detected by species-specific molecular testing; parasite density $\geq$ 500 copies/µL to provide sufficient parasite DNA for multiplex PCR amplification; available archived DNA and repeated infection observations suitable for within-host comparison. As in the *P. falciparum* analysis, *P. vivax* infections were required to be at least 14 days apart to minimise comparisons of persistent parasitaemia from the same blood-stage infection. The final *P. vivax* sequencing dataset comprised 603 samples from 126 children, with 2–13 samples per child (median, 5). Of the 603 sequenced samples, 274 were classified as symptomatic and 329 as asymptomatic. Participant age at enrolment in the final *P. vivax* dataset ranged from 0.8 to 4.3 years (median, 2.1 years). Sampling occurred 0–489 days after enrolment (median, 188 days). Parasite density ranged from 145 to 23,689 parasites /µL (median, 755 parasites /µL). Sequencing was performed across multiple nanopore sequencing batches using EXP-PBC096 barcode kits (**Supplementary Table 1**). Together, these datasets provided longitudinal within-host sampling across distinct transmission settings and age ranges, enabling candidate immune-escape polymorphisms (IEPs) to be inferred by comparing allele turnover at each non-synonymous polymorphic antigen site across infection pairs in which the second infection was symptomatic or asymptomatic.

#### Supplementary Note 2. Targeted Nanopore long-read sequencing

Hybridisation probes for targeted long-read sequencing of *P. falciparum* antigens were designed using *Probe-Maker*, a custom probe-design pipeline developed for this study. *Probe-Maker* generated a capture panel that tiled across antigen loci while preferentially targeting conserved sequence blocks[4], ensuring that probes remained effective for genetically diverse field isolates rather than being optimised only for the 3D7 reference sequence. *Probe-Maker* used the *P. falciparum* 3D7 reference genome and population-variation data from a previously published study[5] to identify candidate probe-binding regions within each target antigen locus, including intronic sequence where appropriate. For each gene, the pipeline scanned the target interval and prioritised regions with low observed polymorphism across available parasite genomes. Candidate probes were designed as 120-bp reverse-complement oligonucleotides and spaced approximately 500–750 bp apart across each target locus to enrich for long nanopore reads spanning the intervening sequence. Candidate probes were evaluated for sequence conservation, melting temperature and specificity. Because hybridisation capture was performed at 60 °C, probes were required to have predicted melting temperatures above the hybridisation temperature. To maintain capture performance in genetically diverse field samples, Probe-Maker allowed up to seven single-nucleotide mismatches per 120-mer when assessing population diversity at each probe-binding site.

Candidate probes were then screened by *BLAST*[6] to exclude probes with substantial similarity to human DNA, other *Plasmodium* species or non-target regions of the *P. falciparum* genome. The final *P. falciparum* capture panel comprised 239 custom-designed biotinylated 120-mer xGen Discovery probes (Integrated DNA Technologies) targeting 34 antigen genes (**Supplementary Table 2, Supplementary Data 1**). *Probe-Maker* source code is available at https://github.com/myonaung/Probe-Maker. The panel also included *Pfs25* (PF3D7_1031000), a mosquito-stage transmission antigen with limited reported sequence diversity, which was targeted as a comparative antigen to provide a low-diversity benchmark against which diversity and immune-escape signatures at blood-stage antigens could be interpreted.

Most *P. falciparum*–positive clinical samples contained substantial host DNA contamination, with the human genome approximately 100-fold larger than the 23-Mb parasite genome. Even low levels of host DNA, therefore, represented a major confounder for downstream sequencing. To reduce host DNA before targeted enrichment, clinical samples underwent methylation-dependent digestion to preferentially degrade human DNA. The remaining parasite DNA was subsequently enriched using random whole-genome amplification (rWGA; GenomiPhi™ V2), as described previously[7]. Given the large number of samples to be sequenced, DNA was quantified for a representative subset only, with total input concentrations (depleted host plus parasite) for rWGA ranging from 5 to 20 ng/µL.

PCR-compatible oligonucleotides targeting 15 *P. vivax* antigen genes were designed using *PrimerPlex* software (Premier Biosoft)[8]. *PrimerPlex* was used to select primer combinations with similar melting temperatures and reduced predicted self-priming or primer-dimer formation. Antigen targets were grouped by expected amplicon size into three primer pools. *Pool-1* amplified shorter fragments of approximately 1.7 kb, whereas *pools-2.1* and *2.2* amplified longer fragments of approximately 4.3 kb. Longer target genes, including *rbp*-family genes, *ron2* and *msp1*, were split into two overlapping fragments; first-half fragments were grouped in *pool 2.1* and second-half fragments in *pool 2.2* (**Supplementary Table 3**). ONT sequencing overhangs were added to the 5′ ends of target-specific primers: forward overhang *5′-TTTCTGTTGGTGCTGATATTGC-3′* and reverse overhang *5′-ACTTGCCTGTCGCTCTATCTTC-3′*. Primer-pair specificity and amplification were first evaluated by singleplex PCR using *P. vivax* P01 control DNA and *P. vivax*-positive clinical samples.

For *P. falciparum*, targeted long-read sequencing libraries were prepared using an Oxford Nanopore Technologies (ONT) ligation-based workflow with PCR barcoding (SQK-LSK109 with EXP-PBC001/EXP-PBC096). The protocol was optimised for multiplexed sequencing of low-input clinical samples enriched with a custom biotinylated-probe panel, building on previously described long-read hybridisation-capture approaches[4,9] (**Extended Data Fig. 2A**). The detailed protocol is available at protocols.io (https://www.protocols.io/view/targeted-capture-long-read-amplicon-sequencing-dm6gpbybdlzp/v1). In total, 11 sequencing runs generated data from 544 samples, including an initial pilot run used for benchmarking and protocol optimisation. Each subsequent sequencing run followed the manufacturer’s recommendations and used a minimum runtime of 48 h. Sequencing was performed on *MinION* devices (Oxford Nanopore Technologies, UK) using either R9.4.1 or R10.4 flow cell chemistry (**Supplementary Table 1**). To monitor library quality, a subset of samples from each batch was randomly selected for fragment-size assessment using *TapeStation* (Agilent Technologies, USA).

For *P. vivax*, multiplex PCR reactions were performed using a Bio-Rad T100 Thermocycler with cycling conditions and reagent concentrations detailed in **Supplementary Table 3**. The detailed protocol is available at protocols.io (https://www.protocols.io/view/pcr-based-amplicon-sequencing-of-p-vivax-antigens-261gedwddv47/v1) (**Extended Data Fig. 2B**). Library DNA concentration and fragment size were determined using the Qubit dsDNA kit (Thermo Fisher Scientific) and 4200 TapeStation with Genomic DNA ScreenTape and reagents (Agilent Technologies), respectively, before sequencing purified amplicons using ONT ligation sequencing kits SQK-LSK109 and EXP-PBC096. Sequencing was carried out for 48 hours. In total, 7 sequencing runs generated data from 603 samples.

#### Supplementary Note 3. Processing and quality control of long-read sequencing data

Base-calling and barcode demultiplexing were performed using *ONT Guppy v5.0.15* in GPU mode with default parameters. Raw read quality was assessed for each sequencing run using *NanoPlot*[10,11] before mapping. Reads were aligned to the appropriate *Plasmodium* reference genome and target intervals using *minimap2 v2.24*[12,13] with the map-ont preset. Alignments were converted to sorted and indexed *BAM* files with *SAMtools*[14], and only primary, high-quality alignments were retained for coverage assessment, variant calling and phasing.

For targeted *P. falciparum* hybridisation-capture libraries, target enrichment was assessed using synthetic mock infections approximating 1% parasitaemia[15] (**Supplementary Table 4**). Enriched libraries captured with the custom hybridisation probe set were compared with unenriched libraries sequenced after random whole-genome amplification. The proportion of reads mapping to targeted regions was used as the primary enrichment metric. Targeted enrichment increased the proportion of reads mapping to targeted regions by 0.5-1.1 log-fold relative to unenriched libraries (**Supplementary Fig. 1A**). Coverage across representative genes, including *ama1*, *csp*, *eba175* and trep, was high and uniform in enriched samples (**Supplementary Fig. 1B**). Across mock and clinical sequencing runs, median raw read length (N50) was approximately 1,000 bp and mean raw read quality was approximately Q14. After mapping, average base quality was approximately Q20, and enriched samples showed high mapping quality (MAPQ = 60). Sequencing quality was evaluated using read depth and breadth of coverage across targeted antigen loci (**Supplementary Table 4**). Samples in which ≥50% of targeted bases had <5× coverage were excluded from further analysis. For samples passing this threshold, each antigen was assessed separately, and antigens with >50% missing positions at ≥5× coverage were excluded from downstream analyses. These thresholds retained loci with sufficient information for reliable single-nucleotide variant (SNV) detection, haplotype reconstruction and within-host comparison.

Our analyses focused on single-nucleotide variants (SNVs), because nanopore indel calls are less reliable in low-complexity and repeat-containing regions. SNVs were called within target intervals using *Longshot v0.4.5*[16] and *PEPPER r0.7*[17]. Both caller outputs were intersected with the targeted BED panel to restrict analyses to intended gene regions. Concordant SNVs detected by both callers were retained as high-confidence calls. Caller-specific SNVs were converted to feature tables and evaluated using radial-kernel support vector machine classifiers[18] trained separately for *Longshot* and *PEPPER* on an in-house reference panel of known true and false variants, including variants curated from reference strains and prior MalariaGEN Pf3k data[5] (*available on request*). The models incorporated caller-specific measures of variant quality, read depth, genotype quality, allele support and local sequence or alignment context. Variant calling used caller-specific quality settings, and caller-specific SNVs were retained only when classified as high confidence by the corresponding SVM; complete parameters and filtering scripts are available on https://github.com/myonaung/plasmodium-iep-analysis. This conservative filtering reduced stochastic nanopore base-calling artefacts while retaining variants with consistent read support. Final VCFs were normalised, compressed and indexed with *bgzip* and *tabix*, merged with *BCFtools*, and filtered to remove low-confidence and singleton SNVs (**Extended Data Fig. 3)**. Final SNVs were phased using *WhatsHap*[19] and *SHAPEIT4 v4.2*[20] using filtered primary alignments. Scripts used for SNV calling, caller-specific filtering, VCF merging and haplotype phasing are available on https://github.com/myonaung/plasmodium-iep-analysis.

Synthetic 3D7 and 3D7 + BB12 mock infections were used to benchmark the targeted-capture and analysis workflow, confirm depth thresholds and evaluate expected recovery of true SNVs under clonal and mixed-infection conditions (**Supplementary Table 4**). These included a clonal 3D7 control and two mixed-strain 3D7 + BB12 controls with expected strain ratios of 60:40 and 90:10. The mock libraries were sequenced at approximately 150–200X coverage and assessed across targeted intervals represented in the assay BED file, with the highly polymorphic and repeat-free *ama1* gene used as a benchmark locus because strain-level differences between 3D7 and BB12 are well characterised. In the 3D7-only control, any non-reference alleles relative to the 3D7 reference were treated as false-positive calls, providing an estimate of baseline false discovery. Across the sequencing run, the final filtering strategy produced no false SNVs at 15–250X coverage, whereas false-positive calls increased below 5X depth (**Supplementary Table 5**). In the mixed-strain controls, recovery of expected *ama1* SNVs was high when the minor clone represented approximately one-third of the infection, with 31 of 32 expected SNVs recovered and no false-positive calls with our method in comparison to other variant callers such as *Freebayes*[21] and *BCFtools*[22,23] (**Supplementary Figs. 1C-D, Table S5**). Recovery was lower when the minor clone represented <10% of the infection, although precision remained high (**Supplementary Table 5**). Down-sampling of the mixed-infection data using *seqtk*[24] showed that true-variant recovery remained stable at 15–50x coverage but declined substantially at 5x (**Supplementary Figs. 1D-E**). These results supported excluding samples or genes with <5x coverage and requiring ≥10x coverage for reliable minor-clone detection. These thresholds were subsequently applied to the cohort sequencing datasets.

#### Supplementary Note 4. Computational analysis of the MalariaGEN global open-access dataset

The Pf7 release comprised 20,646 *P. falciparum* field isolates[25]. Reads mapping to the *P. falciparum* 3D7 v3 reference genome, variant discovery, and joint genotyping were performed as previously described using *GATK v4*[26], generating chromosome-level VCFs. We restricted analyses to the core genome by removing all subtelomeric, internal hypervariable, centromeric, mitochondrial and apicoplast regions, and retaining only SNPs that passed all quality filters[5]. Remaining variants were filtered to remove low-depth sites (total read depth <5) and sites with poor mapping quality (QUAL <50) and loci with excessive missingness, defined as >10% missing genotypes in the nuclear genome and >30% in the organellar genomes to reflect their distinct coverage profiles. After removing remaining indels or complex alleles, chromosome-level VCFs were merged with *BCFtools* to produce a single whole-genome SNP VCF. Samples with >20% missing genotypes across the filtered SNPs were removed, and only variants annotated as PASS were retained. Multiplicity of infection (MOI) was assessed by estimating allele frequencies at the WHO-defined regional level[25] and inferring strain composition with *DEploid*[27] *and moimix*[28], which estimated the number of strains and the major-clone proportion for each sample (**Supplementary Fig. 2)**. Samples with MOI = 1 or with a dominant clone proportion >95% were treated as effectively clonal. Samples with MOI ≥2 were assessed for read-depth sufficiency, requiring ≥20X coverage for MOI = 2 isolates and ≥30X coverage for MOI >2 isolates to support haplotype phasing. For clonal samples, haplotypes were assigned using the allele with the higher allelic depth. For MOI-2 samples with a dominant clone (>65%), haplotypes were similarly assigned using depth-based allele support; for MOI-3 samples, only the major-clone haplotype was extracted from high-depth sites. MOI-2 samples with balanced strain proportions (50:50) were phased using *SHAPEIT4*[20] on the full high-quality callset, and the phased haplotypes were then extracted for each target sample. For other isolates, allelic depth values were preferentially used to phase and resolve the haplotypes. After phasing, remaining low-quality variants were removed using a >10% missingness threshold across the final callset, consistent SNP identifiers were assigned, and the dataset was converted into *PLINK* formats[29] for population clustering. Population structure was evaluated using linkage disequilibrium (LD) pruning and principal component analysis (PCA) to confirm clustering consistency and to exclude potential outliers (**Supplementary Fig. 2**).

The Pv4 release comprised 1,895 *P. vivax* isolates[30]. Chromosome-level VCFs were downloaded from the Sanger FTP server and processed following a workflow analogous to Pf7 dataset. We first restricted analyses to the core genome by removing subtelomeric regions, internal hypervariable segments, mitochondrial and apicoplast contigs, and short unplaced scaffolds, retaining only high-confidence SNPs that passed standard quality filters[31]. Remaining variants were filtered to remove low-depth sites (total read depth <5), sites with poor mapping quality (QUAL <50), and loci with excessive missingness. Because *P. vivax* infections typically have lower parasitaemia and consequently lower sequencing coverage and read depth than *P. falciparum* infections, Pv4 dataset filtering thresholds were adjusted by excluding SNPs with >20% missing genotypes and samples with >30% missingness across the SNP callset. After quality filtering, remaining indels and complex alleles were removed using *BCFtools*, and all chromosome-level VCFs were then merged into a unified whole-genome SNP-only VCF. Pv4 data were processed using the same MOI estimation, haplotype-resolution and population-structure workflow described for Pf7, with modifications to account for the lower parasitaemia and higher missingness typical of *P. vivax*. Specifically, SNPs with >20% missing genotypes and samples with >30% missingness were excluded before haplotype reconstruction. Mixed infections were resolved using the same *DEploid*[27] and *moimix*[28] based approach, with depth-based allele assignment for dominant-clone infections and *SHAPEIT4*[20] phasing for balanced MOI-2 infections where required. After phasing, variants with >10% missingness were further removed, SNP identifiers were standardised, and the final dataset was converted to PLINK format[29] for LD pruning, PCA-based assessment of population structure and outlier detection (**Supplementary Fig. 2**).

#### Supplementary Note 5. Bayesian mixed-effects modelling

The Bayesian model identifies polymorphic amino-acid sites whose within-host turnover is enriched before symptomatic infections relative to asymptomatic background turnover (**Extended Data Fig. 4**). Mismatch indicators were modelled at the pair-site level using Bayesian mixed-effects logistic regression. For pair-site observation i, the response was defined as:

$$y_i \sim Bernoulli(p_i)$$

$$\begin{aligned} logit(p_i) = {} & \alpha + \beta_1 \, second\_status_i + \beta_2 \, molFOI_{i,scaled} + u_{site[i]} \\ & + v_{site[i]} \, second\_status_i + w_{participant[i]} \end{aligned}$$

Here, $second\_status_i$ was coded as one when the second infection in the pair was symptomatic and zero otherwise. The coefficient β1 captured the average enrichment of allele replacement before symptomatic infections, while β2 adjusted for the molecular force of infection (molFOI)[32]. The site-specific random intercept allowed baseline turnover to vary among polymorphic sites, the site-specific random slope allows the clinical enrichment effect to vary by site, and the participant random intercept accounted for repeated observations within the same individual. Posterior draws from the fitted model were used to estimate, for each site, the probability that the mismatch was higher before symptomatic infections than before asymptomatic infections:

$$Pr(p_l^C > p_l^U \mid data)$$

A second posterior contrast compared the symptomatic mismatch probability with the expected background mismatch probability; this contrast was required to exceed the corresponding asymptomatic contrast:

$$Pr(p_l^C > p_{l,expected} \mid data) > Pr(p_l^U > p_{l,expected} \mid data)$$

Sites were prioritised as candidate immune-escape polymorphisms (IEPs) if they were non-synonymous variants that passed dominant-allele frequency filtering, exceeded the posterior threshold for higher symptomatic mismatch, and showed greater enrichment above background in symptomatic than asymptomatic transitions. This final contrast was used as the immune-escape potential score. The model was fitted independently for each antigen. Amino-acid alignments were converted into pairwise transition records, with one row per callable site and consecutive infection pair. Sites were retained for high-confidence classification only if they had at least 20 callable observations, at least three symptomatic-transition mismatch events and an expected background mismatch probability of at least 0.01. Posterior sampling used four chains, 4,000 iterations per chain, 2,000 warm-up iterations, *adapt_delta* set to 0.99 and maximum tree depth set to 15. Site-level summaries included posterior mismatch probabilities, dominant allele frequency, global polymorphism status and final candidate classification. Candidate IEPs were further required to be non-synonymous variants in the corresponding population dataset (Pf7 or Pv4) to show posterior support for higher mismatch in symptomatic than asymptomatic transitions ($P(S>A) >= 0.80$), posterior support for symptomatic mismatch exceeding background expectation, and to have stronger posterior enrichment above background in symptomatic than asymptomatic transitions (**Extended Data Table 1**). The $P(S>A) >= 0.80$ threshold was selected after sensitivity checks across posterior-support cut-offs because it retained biologically plausible candidate sites while avoiding overly permissive inclusion of weakly supported polymorphisms. Scripts used for model fitting, posterior summarisation and candidate-site classification are available on https://github.com/myonaung/plasmodium-iep-analysis. For downstream comparative analyses, position-level records were collapsed where needed so that each antigen position contributed a single representative record. These sites are interpreted as IEPs, not as individually validated causal determinants of immune escape. The classification was therefore used as a prioritisation framework to define putative serotypes, compare antigenic diversity, and select variants for downstream functional analysis. Candidate sites (IEPs) were then linked to residue-level structural, biochemical, immunological and population-genetic annotations. For infections with MOI > 1, pairwise comparisons were made using the first minor clone detected in each infection episode; major and minor clone sequences were otherwise treated equivalently when defining amino-acid mismatches, so clone rank was not modelled as an additional covariate.

#### Supplementary Note 6. Estimation of putative antigen serotype representations

Similar to genome-predicted serotype prevalence approaches used for *Klebsiella pneumoniae* vaccine-coverage estimation[33], the computational workflow described here is used to estimate the geographic distribution of putative antigen serotypes and the representation of single-serotype and multi-serotype candidate antigen profiles. Estimates should be interpreted as a prevalence of circulating putative serotype profiles. High representation indicates that a candidate profile, or profile combination matches a larger fraction of observed antigenic profiles in each population. These estimates are not direct measures of clinical vaccine efficacy because they do not account for host immunity, antibody quality, vaccine-induced boosting, age, transmission intensity, or other determinants of protection. The analysis used *SnpEff*-annotated[34] gene-level VCFs for vaccine-relevant *P. falciparum* antigens, sample-level metadata from the MalariaGEN Pf7 release[25]. For each isolate, the VCFs provided the observed amino-acid states at nonsynonymous polymorphic sites within each antigen. Metadata provided country, study and sampling information. Amino-acid positions were specified according to candidate IEPs, and serotype profiles were constructed from the allele states at those positions. For broader antigen-level analyses, profiles could also be defined using any specified nonsynonymous variants. For each antigen, isolates were assigned to a putative serotype profile based on the amino-acid alleles observed at the selected sites. Let A denote the set of selected amino-acid positions for an antigen. For isolate i, the serotype profile was defined as:

$$h_i = (a_{i1}, a_{i2}, \ldots, a_{iK}), \; k \in A$$

where K is the number of selected positions and the allele term is the amino-acid state observed in isolate i at position k. Missing or uncallable positions were retained as missing states, and profiles with insufficient callable information were excluded from ranked serotype-representation estimates. For comparison with the reference allele, the reference profile was defined using the same amino-acid positions and the corresponding reference alleles. This ensured that reference-allele representation and immune-escape-informed putative serotype representation were evaluated on the same positional basis. Putative serotype frequencies were estimated within each geographic region. For country c and serotype profile h, adjusted representation was calculated as:

$$p_{ch} = \frac{n_{ch}}{N_c}$$

where the numerator is the cluster-adjusted count for profile h in country c and the denominator is the total cluster-adjusted number of callable profiles in that country. Where sample sizes were sufficient, putative serotype prevalence was estimated with partial pooling across countries to stabilise estimates in limited-sampling settings. For computationally efficient country ranking and mapping, a Dirichlet posterior approximation was also used to estimate profile probabilities from adjusted counts with weak pseudocount regularisation. Both approaches produced posterior summaries for each country and serotype profile.

$$\theta_c \mid n_c \sim Dirichlet(n_c + \alpha)$$

Representation of selected putative serotype profiles was estimated as the proportion of isolates whose observed antigen profile matched at least one profile in the selected set. For a set S containing one or more putative serotype profiles, representation in country c was calculated as:

$$C_c(S) = \frac{\Sigma_i \, w_i \, I(h_i \in S)}{\Sigma_i \, w_i}$$

where the serotype-profile term denotes the profile of isolate i, the weight term is the cluster-adjustment weight and the indicator term equals one when the isolate matches at least one profile in S. Putative serotype profiles were ranked by their adjusted prevalence, and cumulative representation was calculated after adding the first-ranked profile, the first two profiles, the first three profiles and additional profiles as specified. This ranking provided an approximate comparison of monovalent and multivalent candidate antigen compositions. Reference-allele representation was calculated separately by replacing S with the reference profile. Countries without sufficient callable data were left uncoloured. For each antigen, maps were generated for the most frequent single serotype, the cumulative representation of two-serotype and three-serotype combinations and the corresponding reference-allele profile. The same geographic strata and cluster-adjustment procedure were used across all panels. Scripts used for serotype-profile construction, and representation estimation are available on https://github.com/myonaung/plasmodium-iep-analysis.

The *P. falciparum* CSP C-terminal region was used here as a case study to illustrate how IEP-defined putative serotypes can be projected onto global genomic data to assess reference-allele representation and prioritise multivalent antigen combinations. Geographic patterns of serotype representation were broadly consistent between the pre–CSP vaccine era (before 2009) and the CSP vaccine era (from 2009 onwards), with 2009 marking the onset of multi-country phase III evaluation of RTS,S/AS01[35] (**Extended Data Fig. 6)**. Across both eras, the 3D7-like putative serotype showed geographically heterogeneous representation, with lower representation in several African settings. In contrast, representation increased progressively when additional putative serotypes were included, with two-, three- and four-serotype sets providing broader geographic coverage than the 3D7-like serotype alone. These results demonstrate how IEP-defined putative serotypes can identify populations where reference-based CSP vaccines may be antigenically mismatched and can guide selection of candidate serotype combinations for broader population-level representation.

#### Supplementary Note 7. Genome-wide prioritisation of candidate antigens with immune-escape-like residue signatures

Building on random-forest-based[36] positive-unlabelled learning approaches previously used for genome-wide malaria vaccine-antigen prioritisation[37], we developed a residue-level machine-learning workflow to identify *P. falciparum* nonsynonymous polymorphisms with immune-escape-like residue features and to summarise these signals at the gene level. We intended this analysis as a genome-wide prioritisation step, not causal validation of individual genes or residues. High-confidence candidate immune-escape polymorphisms (IEPs) identified using the Bayesian mixed-effects model (**Supplementary Note 5**) were treated as labelled positives. Other nonsynonymous polymorphic residues observed in the Papua New Guinea subset of the Pf7 dataset (**Supplementary Note 4**) were treated as unlabelled rather than true negatives. Each nonsynonymous polymorphic residue was annotated with immunological, structural and PNG-focused population-genetic features, including linear and conformational B-cell epitope propensity, secondary structure, intrinsic disorder, relative solvent accessibility and *Tajima’s D*. Because candidate IEPs were inferred from Papua New Guinea longitudinal cohort data, population-genetic features were interpreted as PNG-specific.

A bagged (bootstrap aggregating) positive-unlabelled random-forest model (*PURF*) was fitted by repeatedly comparing labelled IEPs with random subsets of unlabelled nonsynonymous sites used as provisional negatives. Models were tuned across positive-class prior values from 0.1 to 0.9 using 500 trees, and the final model was fitted with 2,000 trees. Prior to *PURF*, pairwise feature correlations were calculated using Spearman’s rank correlation coefficient ($\rho$), and for each highly correlated pair ($\rho > 0.50$), one of the two features was excluded. The selected model generated a *PURF* score for each nonsynonymous polymorphic residue, representing the degree to which that site resembled the labelled IEP feature profile. We then summarised site-level *PURF* scores by gene, and interpreted genes with high-scoring IEP-like nonsynonymous sites (i.e., genes with immune escape potential) as candidates enriched for immune-escape-like signatures in the Papua New Guinea population. Positive-level tuning showed that known-positive and reference-antigen AUCs remained near-perfect across conservative to intermediate settings, whereas unlabelled score separation was maximal at a positive level of 0.1 (**Supplementary Fig. 4)**. We therefore used 0.1 as a conservative threshold to prioritise high-confidence candidate immune-escape polymorphisms.

As an internal negative-control analysis, housekeeping genes were defined from the *P. falciparum* 3D7 genome annotation by selecting genes annotated with core cellular functions, including ribosomal, translation, proteasome, chaperone, histone, tubulin, actin, glycolytic and other central metabolic processes. The same site-level *PURF* scoring framework was applied to these genes to assess whether high-scoring IEP-like nonsynonymous sites were depleted from this negative-control set. Feature contributions were assessed using permutation-based decreases in known-positive classification performance and genome-wide feature-space relationships. Scripts are available on https://github.com/myonaung/plasmodium-iep-analysis.

#### Supplementary Note 8. Relationship between AMA1 candidate immune-escape polymorphisms (IEPs) and antibody cross-reactivity

Published *P. falciparum* AMA1 antibody-recognition and growth-inhibition datasets[38,39] were used as an independent comparison to test whether greater IEP distance between AMA1 alleles corresponded to reduced antibody cross-reactivity, but did not establish that individual IEPs directly caused antibody escape. Terheggen *et al.*[39] measured naturally acquired human antibody cross-reactivity using competition ELISA against 11 AMA1 alleles. The complete matrix comprised 55 pairwise allele comparisons after averaging reciprocal directions. Drew *et al.*[38] measured functional cross-inhibition using antibodies raised in rabbits against individual recombinant AMA1 alleles and tested against parasite isolates in growth-inhibition assays. This dataset contributed 32 directional comparisons among nine alleles, representing 26 unique allele pairs. Together, the datasets provided 87 study-specific AMA1 allele comparisons (**Supplementary Data 2**). Antibody outputs were transformed so that higher values consistently represented reduced antibody cross-reactivity or cross-inhibition. For the competition-ELISA dataset, allele specificity was calculated as 100 minus mean reciprocal antibody cross-reactivity. For the growth-inhibition dataset, it was calculated as 100 minus homologous-normalised cross-inhibition. Values were converted to within-study z-scores by subtracting the mean transformed antibody outcome across all comparisons within each study and dividing by its standard deviation. Higher values therefore represented lower cross-reactivity or cross-inhibition relative to other AMA1 comparisons measured using the same assay. Amino-acid differences between AMA1 alleles were counted within the assayed prodomain and ectodomain region (amino acids 25–546). Four distance measures were evaluated: all amino-acid differences, IEP differences, non-IEP differences and candidate IEP differences within the C1L/hydrophobic-pocket region[40]. Non-IEP distance was calculated by subtracting the number of IEP differences from the total amino-acid distance.

After adjustment for study, IEP distance explained additional variation in antibody cross-reactivity ($\Delta R^2 = 0.126$, $P = 0.003$), whereas non-IEP distance contributed little explanatory power ($\Delta R^2 = 0.011$, $P = 0.516$). C1L-region IEP distance showed a similar association to all IEP distance ($\Delta R^2 = 0.128$, $P = 0.001$). Because comparisons sharing the same AMA1 allele were not statistically independent, significance was evaluated using 10,000 permutations of allele labels restricted within each study. This preserved the allele-pair structure and study-specific outcome distributions. Associations differed between the human competition-ELISA and rabbit growth-inhibition datasets. Notably, C1L IEP distance showed a stronger association with cross-inhibition in the rabbit dataset ($R^2 = 0.267$, $P = 0.002$), which measured experimentally induced functional antibodies without confounding by previous malaria exposure. By contrast, the human binding responses may reflect cumulative exposure to multiple circulating AMA1 variants. Although the overall associations were modest, these complementary datasets support candidate IEPs, particularly those in C1L, as markers of antibody-relevant AMA1 diversity.

### Figures

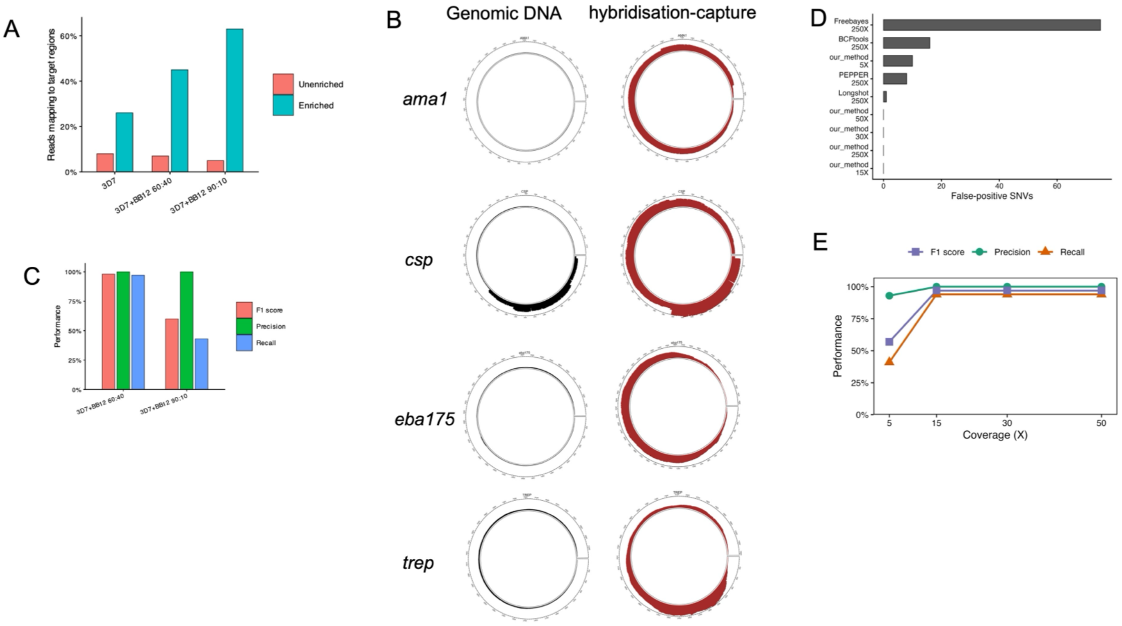


**Supplementary Figure 1. Benchmarking of targeted long-read enrichment and variant calling on synthetic *P. falciparum* mock infections.** (A) Target enrichment across mock mixtures (3D7 alone, and 3D7+BB12 at 60:40 and 90:10), showing the proportion of reads mapping to targeted antigen regions for unenriched versus enriched libraries (B) Coverage profiles for four representative full-length genes (*ama1*, *csp*, *eba175*, *trep*) shown as circular plots, comparing genomic DNA (unenriched) with hybridisation-capture (enriched); ring height represents depth of coverage. (C) Recovery of expected *ama1* SNVs in the 3D7+BB12 60:40 and 90:10 mixtures, summarised by F1 score, precision and recall. (D) False-positive SNV calls in a high-depth 3D7-only control, comparing variant callers (*Freebayes*, *BCFtools*, *PEPPER*, *Longshot*) at 250X against our method across a range of downsampled depths (5X–250X). (E) Effect of read depth (5X, 15X, 30X, 50X) on true-variant detection accuracy in synthetic mixed infections. Precision is the fraction of called SNVs that are genuine (true positives ÷ all calls); recall (sensitivity) is the fraction of expected SNVs that were detected (true positives ÷ all expected variants); F1 score is the harmonic mean of precision and recall.

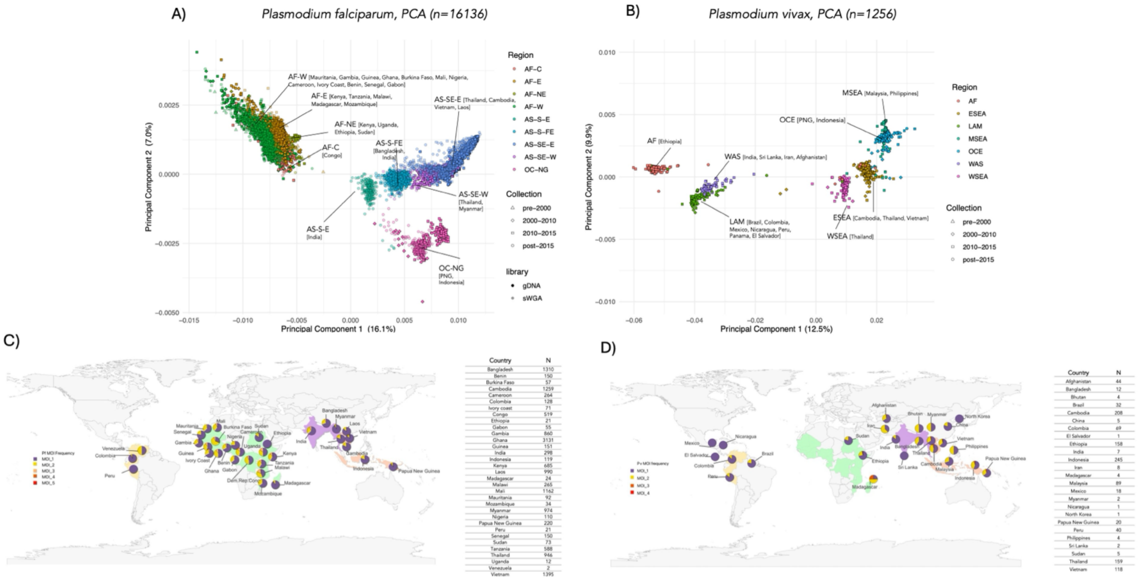


| Country | N |
| --- | --- |
| Bangladesh | 1310 |
| Benin | 150 |
| Burkina Faso | 57 |
| Cambodia | 1259 |
| Cameroon | 264 |
| Colombia | 128 |
| Ivory coast | 71 |
| Congo | 519 |
| Ethiopia | 21 |
| Gabon | 55 |
| Gambia | 860 |
| Ghana | 3131 |
| Guinea | 151 |
| India | 298 |
| Indonesia | 119 |
| Kenya | 685 |
| Laos | 990 |
| Madagascar | 24 |
| Malawi | 265 |
| Mali | 1162 |
| Mauritania | 92 |
| Mozambique | 34 |
| Myanmar | 974 |
| Nigeria | 110 |
| Papua New Guinea | 220 |
| Peru | 21 |
| Senegal | 150 |
| Sudan | 73 |
| Tanzania | 588 |
| Thailand | 946 |
| Uganda | 12 |
| Venezuela | 2 |
| Vietnam | 1395 |

| Country | N |
| --- | --- |
| Afghanistan | 44 |
| Bangladesh | 12 |
| Bhutan | 4 |
| Brazil | 32 |
| Cambodia | 208 |
| China | 5 |
| Colombia | 69 |
| El Salvador | 1 |
| Ethiopia | 158 |
| India | 7 |
| Indonesia | 245 |
| Iran | 8 |
| Madagascar | 4 |
| Malaysia | 89 |
| Mexico | 18 |
| Myanmar | 2 |
| Nicaragua | 1 |
| North Korea | 1 |
| Papua New Guinea | 20 |
| Peru | 40 |
| Philippines | 4 |
| Sri Lanka | 2 |
| Sudan | 5 |
| Thailand | 159 |
| Vietnam | 118 |

**Supplementary Figure 2. Global population structure, sampling distribution and multiplicity of infection in the MalariaGEN datasets.** (A, B) Principal component analysis of the quality-controlled *P. falciparum* Pf7 dataset (A; n = 16,136) and *P. vivax* Pv4 dataset (B; n = 1,256). Points represent individual isolates, coloured by geographic region and shaped by collection period; library type is additionally indicated for Pf7. South American *P. falciparum* isolates were excluded from the PCA visualisation due to extreme outliers. (C, D) Geographic distribution and country-level multiplicity-of-infection (MOI) composition of the Pf7 (C) and Pv4 (D) datasets. Pie charts show the proportion of isolates within each MOI category, and adjacent tables report the number of isolates per country.

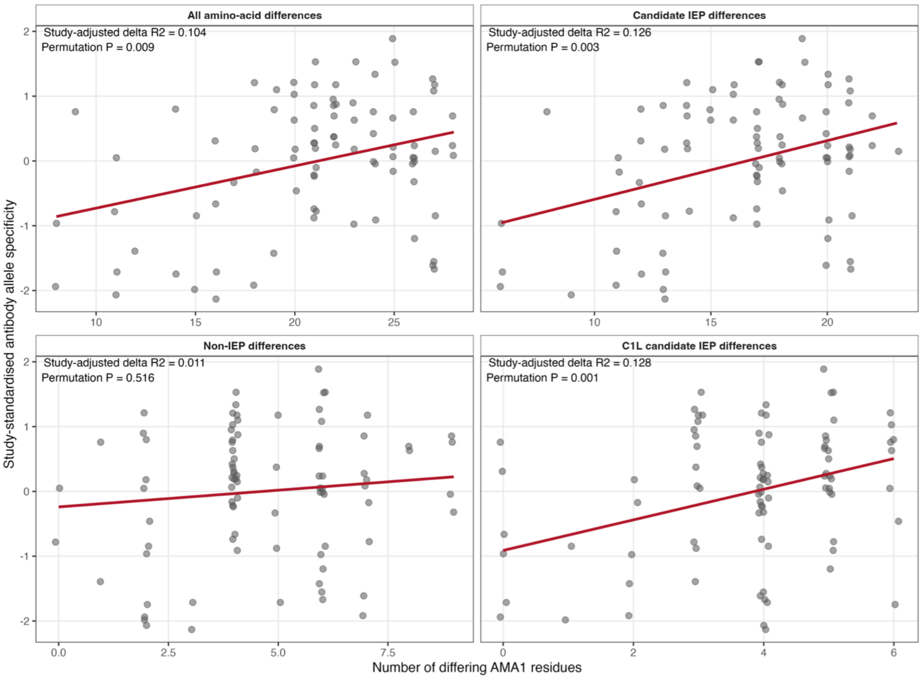


**Supplementary Figure 3. Candidate immune-escape polymorphism distance is associated with antibody cross-reactivity between AMA1 alleles.** Pairwise AMA1 antibody cross-reactivity and cross-inhibition measurements from Terheggen et al. and Drew et al. (*data available at **Supplementary Data 2***) were compared with the number of amino-acid differences between the corresponding AMA1 alleles (n = 87 comparisons). Antibody outcomes were transformed and standardised within each study so that higher values indicate lower cross-reactivity or cross-inhibition. Panels show associations with all amino-acid differences, candidate immune-escape polymorphism (IEP) differences, non-IEP differences and candidate IEP differences within the C1L region. Red lines show study-adjusted linear fits. $\Delta R^2$ represents the additional variance explained by each predictor after accounting for study, and P values were calculated using 10,000 allele-label permutations restricted within each study. Candidate IEP distance, particularly within the C1L region, was associated with antibody allele specificity, whereas non-IEP distance showed no significant association.

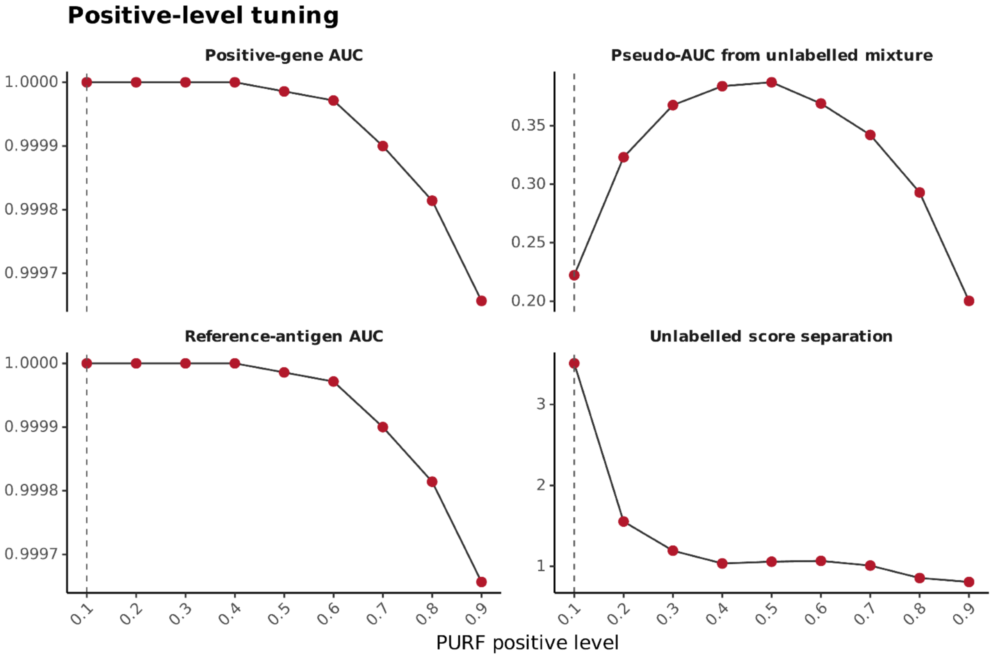


**Supplementary Figure 4. Positive-level tuning for PURF candidate immune-escape polymorphism detection.** Model performance was evaluated across PURF positive-level settings from 0.1 to 0.9. Positive-gene and reference-antigen AUCs remained near-perfect at low-to-intermediate positive levels, indicating stable recovery of known immune-relevant signals. Pseudo-AUC, an AUC-like ranking metric estimated using the unlabelled mixture as background rather than true labelled negatives, peaked at intermediate settings. However, unlabelled score separation was greatest at 0.1, meaning candidate signals were most clearly separated from background at the lowest and strictest positive level tested. The dashed line indicates the selected positive level of 0.1, used to prioritise high-confidence candidate IEPs.
